# Bryophyte bioregionalisation reveals spatially complex floristic structure in an undersampled tropical dry domain

**DOI:** 10.64898/2026.11.27.769706

**Authors:** Jhonyd Jhonata de Oliveira Marmo, Jailton Venilson Ferreira da Silva, Hermeson Cassiano de Oliveira, Yeison Jaroc Lombo-Sanchez, Mércia Patrícia Pereira Silva

**Author notes:** Corresponding author: Jhonyd Jhonata de Oliveira Marmo.

## Abstract

**Aim:** To determine how bryophyte assemblages are organised into floristically distinct bioregions across an undersampled tropical dry domain, focusing on environmental associations and spatial discontinuity.

**Location:** Caatinga Domain, Brazil.

**Taxon:** Bryophytes (mosses, liverworts and hornworts).

**Methods:** Distribution models for taxa with at least two retained occurrences yielded valid models for 465 of 669 taxa. A presence–absence matrix integrated observed occurrences and modelled presences across 1,257 grid cells (0.25°), retaining only observed occurrences for taxa without valid models. Hellinger transformation and *k*-means clustering delineated the bioregions. We selected the partition using cross-validation, spatial diagnostics and sensitivity analyses and refined it spatially with Random Forest. Multivariate generalised linear models assessed floristic differentiation using observed occurrences, accounting for sampling effort and examining sensitivity to spatial dependence. Indicator taxa and exploratory environmental analyses characterised the bioregions, and their internal floristic structure was examined for subdivisions.

**Results:** Three bioregions comprised a xeric core, relatively mesic and elevated mosaics, and transitional mosaics. All were spatially discontinuous, although the xeric bioregion showed greater spatial continuity. Floristic composition differed significantly among the three bioregions in the 253 sampled cells (20.1%), and overall differentiation remained significant in a spatially thinned subsample of 108 cells. Agreement declined when the consensus threshold for modelled presence was relaxed. Elevation and aridity showed the strongest descriptive associations with floristic structure. Subdivision of the mesic bioregion yielded five subregions and seven units overall.

**Main conclusions:** Integrating occurrence records and modelled distributions revealed floristic differentiation and spatial discontinuity across an undersampled tropical dry domain. Geographic discontinuity is consistent with the interplay between dispersal and environmental constraints on establishment, although the relative contributions of these processes remain untested. The resulting regionalisation complements vascular-plant frameworks and provides spatial hypotheses for targeted sampling and biogeographic comparisons.

**Significance Statement:** Biogeographic regionalisations are often constrained by incomplete knowledge of species distributions and limited taxonomic representation. By integrating observed occurrences and modelled distributions of bryophytes, we reveal floristically distinct and spatially discontinuous bioregions within an undersampled tropical dry domain, despite the high dispersal potential of these organisms. Our findings highlight the contribution of historically overlooked taxonomic groups to understanding the spatial organisation of biodiversity and provide a framework for investigating biogeographic patterns in poorly sampled regions.

## Introduction

Identifying bioregions helps characterise the spatial organisation of biodiversity by revealing how species composition differs among assemblages (Kreft & Jetz, 2010). The geographic distribution of these units may reflect interactions among historical processes, dispersal and environmental conditions that influence where species occur (Daru et al., 2017). Organisms vary in their responses to these factors and processes (Ficetola et al., 2021; Rueda et al., 2010). Regionalisations based on a single taxonomic group therefore capture only part of the spatial organisation of biodiversity. A more comprehensive understanding of biogeographic structure requires broader taxonomic representation, as the inclusion of historically overlooked groups can reveal complementary patterns (Govender et al., 2026).

Incomplete knowledge of the geographic distribution of species, known as the *Wallacean shortfall*, is a major obstacle to delineating bioregions (Hortal et al., 2015). Where sampling is spatially uneven, regionalisations based exclusively on occurrence records can reflect variation in sampling effort rather than actual differences in species composition (Daru et al., 2018). This limitation is particularly relevant to seasonally dry tropical forests, which are underrepresented in the scientific literature compared with tropical wet forests (Schröder et al., 2021). The Caatinga Domain illustrates this problem: biodiversity records are concentrated near roads and research centres, leaving other parts of the domain with relatively few records (Correia et al., 2019; Lessa et al., 2019).

Bryophytes are particularly relevant to biogeographic studies because they combine high dispersal potential with a strong dependence on environmental conditions. They comprise approximately 19,500 species worldwide, including mosses (Bryophyta), liverworts (Marchantiophyta) and hornworts (Anthocerotophyta) (Brinda & Atwood, 2026). Their poikilohydric nature makes them particularly sensitive to water availability, while temperature also influences their physiological activity (Proctor & Tuba, 2002). Bryophytes are often associated with humid environments, but they also occur in dry habitats, where many species can tolerate desiccation and survive periods of low water availability (Proctor et al., 2007). Although their spores can be dispersed over long distances by wind (Barbé et al., 2016; Vanderpoorten et al., 2019), the establishment and persistence of bryophyte populations can be constrained by local environmental conditions (Keddy, 1992; Kraft et al., 2015; Löbel & Rydin, 2010).

Existing bioregionalisations of the Caatinga Domain have focused on angiosperms (Moro et al., 2024; Silva & Souza, 2018, 2022). Although the biogeographic organisation of the bryophyte flora remains poorly understood, its inclusion in regionalisation studies can contribute to a more comprehensive biogeographic characterisation of tropical dry environments. Our aim was to delineate bryophyte bioregions in the Caatinga Domain by integrating occurrence records and modelled distributions and to characterise their floristic differentiation, spatial organisation and associations with environmental gradients. We hypothesised that, despite the high dispersal potential of bryophytes, their assemblages would form floristically distinct bioregions associated with environmental gradients.

## Materials and Methods

### Study area

The Caatinga Domain covers approximately 863,000 km² predominantly in northeastern Brazil (IBGE, 2019), and is the largest tropical semi-arid ecoregion in South America (Moro et al., 2016). Its climate is characterised by high temperatures, a prolonged dry season and regional variation in the distribution and seasonality of precipitation (Moro et al., 2016). Mean annual precipitation across the domain ranges from 240 to 1,500 mm (Leal et al., 2005), with values below 500 mm in the driest sectors and reaching or exceeding 1,000 mm in transition zones and on mountain slopes exposed to moist winds (Moro et al., 2016). The terrain includes depressions, plateaus and mountain ranges over crystalline and sedimentary substrates (including limestone), which give rise to soils with contrasting properties. This environmental mosaic supports more than 5,100 species of angiosperms (Gomes et al., 2025) and 667 bryophyte taxa distributed across dry vegetation formations, humid enclaves and ecotones (Marmo et al., 2026). Bryophyte richness and composition in the domain vary with elevation, aridity, precipitation, temperature and seasonality (Marmo & Silva, 2025).

### Floristic and environmental data

We combined previously validated bryophyte occurrence records from the compilation of Marmo et al. (2026) with records from two additional floristic surveys (Appendix S1 in Supporting Information). The resulting dataset comprised 669 taxa.

The initial set of 24 environmental variables (Table S1.2) comprised 19 bioclimatic variables and mean annual vapour pressure deficit from CHELSA v2.1 (Karger et al., 2021), mean annual cloud frequency and intra-annual cloud-frequency seasonality (Wilson & Jetz, 2016), the aridity index from the Global Aridity Index v3.1 (Zomer et al., 2022), and elevation from the Copernicus DEM GLO-30 (ESA, 2022). Predictor selection was based on 10,000 background points randomly sampled across the Caatinga Domain and its 25 km buffer. Highly correlated variables were identified using pairwise Spearman correlations (|ρ| ≥ 0.70). Priority was given to variables that captured distinct aspects of the environment and had documented associations with bryophyte diversity in the Caatinga (Marmo & Silva, 2025). Collinearity among the seven retained predictors was then assessed using variance inflation factors (VIFs). All VIFs were below 10 in a sample of 10,000 cells with complete predictor coverage (Table S1.5). Table S1.4 reports correlations among the retained predictors across all complete pixels in the calibration domain. The final set of seven predictors comprised the aridity index (ARI), mean diurnal temperature range (BIO2), temperature seasonality (BIO4), precipitation seasonality (BIO15), mean monthly precipitation of the coldest quarter (BIO19), mean annual cloud frequency (CLD) and elevation (ELV).

### Species distribution modelling

Species distribution models supplemented the occurrence records to reduce the effects of uneven sampling of the bryophyte flora (Marmo & Silva, 2025) and estimate environmental suitability in areas with few records. We first applied spatial thinning for each taxon at a distance of 1 km (‘spThin::thin’; Aiello-Lammens et al., 2015). Records were then restricted to pixels with complete predictor coverage, retaining a single occurrence per taxon per pixel.

Models were fitted for taxa with at least two retained occurrences, using the ‘S4DM’ package (v0.0.2; Maitner et al., 2026) and the seven previously selected environmental predictors. The predictor layers were harmonised to a spatial resolution of 30 arcseconds by aligning them to a reference raster and applying bilinear interpolation where needed. The layers were then standardised to z-scores using means and standard deviations calculated from pixels with complete predictor coverage within the Caatinga Domain and its 25 km buffer. For each taxon, up to 10,000 background pixels were randomly sampled within 100 km of the retained occurrences, restricted to the buffered domain.

Three algorithms were selected to represent different sensitivity–specificity profiles: Maxnet with higher sensitivity, KDE/KDE with higher specificity, and ruLSIF with intermediate sensitivity and specificity (Maitner et al., 2026). For each algorithm, continuous predictions were converted to binary maps using the fifth percentile of the values predicted at the occurrences used to fit the model. The binary maps were then combined in a voting ensemble. At each pixel, the number of algorithms predicting presence (0–3) indicated the degree of agreement. Because performance metrics provide a limited basis for choosing algorithms for taxa with few occurrences (Maitner et al., 2026), sensitivity, specificity, accuracy and the true skill statistic (TSS) were calculated from the training data solely for diagnostic purposes. After excluding fits that failed or yielded degenerate predictions, we obtained valid models for 465 taxa. Appendix S1 presents the modelling checklist based on Feng et al. (2019). Tables S1.1 and S1.3 detail the results by category and by taxon, respectively.

### Bioregionalisation

#### Delineation of bioregions and selection of the number of groups

An integrated presence–absence matrix combined observed occurrences and modelled species distributions on a 0.25° × 0.25° grid intersecting the Caatinga Domain. Given the scale dependence of environmental correlates of bryophyte assemblages (Mota de Oliveira & ter Steege, 2015; Hurtado et al., 2025), this spatial resolution was adopted to balance the spatial aggregation of occurrence records with the retention of sufficient sampling units to capture regional floristic and environmental variation. Each grid cell was treated as a sampling unit, with the set of taxa present representing a bryophyte assemblage. For the integrated matrix, each confirmed occurrence was assigned to the full 0.25° grid cell containing the centre of the 30-arcsecond raster pixel in which the record fell. A modelled presence required the centre of at least one pixel classified as present within the Caatinga Domain to fall within the grid cell. Taxa without valid species distribution models were represented exclusively by observed occurrences. Only non-empty grid cells were included in the clustering analyses (Appendix S2).

Bioregions were delineated from the integrated matrix by adapting the clustering procedure proposed by Mateo et al. (2013). The matrix was first subjected to a Hellinger transformation (‘vegan::decostand’; Legendre & Gallagher, 2001; Oksanen et al., 2026) to reduce the influence of differences in richness among assemblages. Grid cells were then grouped using *k*-means (‘stats::kmeans’) based on Euclidean distances in the transformed floristic space. The number of groups ranged from *k* = 2 to *k* = 13, spanning the range suggested by earlier regionalisations (Andrade-Lima, 1981; Moro et al., 2016; Queiroz, 2006; Silva & Souza, 2018, 2022; Velloso et al., 2002).

The main scenario was defined *a priori* and comprised the integrated matrix of 669 taxa, requiring unanimous agreement among the three algorithms for modelled presence and thus adopting the most conservative consensus threshold. Three alternative scenarios were evaluated to assess sensitivity to the consensus threshold (at least one or at least two votes) and to the inclusion of taxa without valid species distribution models (matrix restricted to 465 modelled taxa with unanimous agreement). As an alternative approach to Hellinger–*k*-means, we calculated Simpson turnover dissimilarity (*β*_sim_; ‘betapart::beta.pair’; Baselga & Orme, 2012) from the main integrated matrix and used it for hierarchical clustering with the unweighted pair-group method with arithmetic mean (UPGMA; ‘stats::hclust’). We compared the maps visually and quantified agreement between the main partition and each alternative partition at the same value of *k* using the adjusted Rand index (Hubert & Arabie, 1985), calculated over the grid cells common to each comparison.

For each value of *k*, we ran the *k*-means algorithm with 100 random starts and a maximum of 1,000 iterations. In the main scenario, the number of bioregions was evaluated by 50-fold cross-validation (Rueda et al., 2010; Mateo et al., 2013). To avoid unnecessary subdivisions (Yates et al., 2023), stopping thresholds of 3% and 5% for the relative reduction in error were used to define the range of candidate regionalisations. Within this range, spatial coherence and discontinuity were assessed using the cluster-size-weighted mean of Moran’s I and the number of spatially connected components, respectively (Appendix S2). The final solution was selected by considering parsimony, the spatial diagnostics, the consistency of partitions across sensitivity analyses and their biogeographic interpretability.

#### Spatial refinement and projection

Random Forest was used to project and spatially refine the floristically defined bioregions (‘ranger’; 1,000 trees, *mtry* = 3, minimum node size = 5; Wright & Ziegler, 2017). The model also assigned bioregions to areas corresponding to grid cells that remained unclassified in the main scenario. The bioregions delineated by clustering were used as the response variable and the previously selected environmental variables as predictors. This followed a two-stage regionalisation approach in which groups are first defined from assemblage composition and then projected spatially using their relationships with the environment (Hill et al., 2020; Snelder et al., 2010). For each classified 0.25° grid cell, environmental predictors were averaged across its constituent pixels. Model performance was assessed using out-of-bag (OOB) accuracy. The fitted model was then projected at the pixel level, assigning each pixel to the bioregion with the highest predicted class probability, which was used as a measure of spatial classification support.

### Floristic and environmental characterisation of bioregions

#### Floristic differentiation and environmental patterns of the flora

Indicator taxa were identified from the integrated matrix using the *Indicator Value* index (IndVal; Dufrêne & Legendre, 1997), calculated with ‘indicspecies::multipatt’ (De Cáceres & Legendre, 2009), restricting associations to individual bioregions and retaining differences in group sizes. Significance was assessed using 999 permutations, with p-values adjusted by the Benjamini–Hochberg procedure (adjusted *p* < 0.05). The two components of IndVal were specificity (A), the proportion of a taxon’s presences within a given bioregion relative to all its presences, and fidelity (B), the proportion of cells occupied by the taxon within that bioregion. From the integrated matrix, we calculated total taxon richness, median richness per grid cell and the number of taxa restricted to each bioregion.

We tested for differences in observed floristic composition among bioregions using multivariate generalised linear models with a binomial distribution (‘mvabund::manyglm’; Wang et al., 2012). The response matrix comprised presences and absences derived exclusively from occurrence records in the sampled 0.25° grid cells. The original record coordinates were intersected directly with the 0.25° vector grid clipped to the Caatinga Domain (Appendix S3). Bioregion was included as an explanatory variable and sampling effort as a covariate, expressed as log(1 + number of records per cell). Significance was assessed using likelihood-ratio tests with 999 *PIT-trap* resamples. The same modelling procedure was applied to pairwise comparisons between bioregions, with *p*-values adjusted using the Benjamini–Hochberg procedure (Appendix S3). We assessed residual spatial autocorrelation (Table S3.7) and repeated the global test using spatially thinned grid cells within the sampling-effort range shared by all three bioregions (Appendix S3).

For bryophyte genera present in at least 10 cells in the integrated matrix, the median and interquartile range (IQR) of cell-level ARI values represented their position and breadth along the aridity gradient, respectively (Vleminckx et al., 2023). The lower (Q25) and upper (Q75) quartiles of the genus-level IQR distribution defined three relative breadth classes: *specialist-like* (IQR ≤ Q25), intermediate (Q25 < IQR < Q75) and *generalist-like* (IQR ≥ Q75). These classes describe relative regional aridity breadth rather than intrinsic ecological specialisation.

#### Environmental differentiation and floristic–environmental relationships

Spatial autocorrelation in the environmental predictors was assessed with Moran’s *I* using 999 permutations (‘spdep::moran.mc’; Bivand & Wong, 2018), with p-values adjusted by the Benjamini–Hochberg procedure. Given the strong spatial autocorrelation and the fact that the same environmental predictors were used to model part of the floristic composition in the integrated matrix, environmental contrasts and floristic–environmental associations were interpreted descriptively rather than as independent evidence of environmental filtering. For each predictor, regional medians were calculated from cell-level values and standardised across bioregions as z-scores. To visualise floristic structure, we used three-dimensional non-metric multidimensional scaling (NMDS) based on Euclidean distances calculated from the Hellinger-transformed integrated matrix (‘vegan::metaMDS’). Environmental vectors were then fitted to the ordination with ‘vegan::envfit’, using their directions and associated R² values to describe associations between environmental gradients and floristic structure. The vegetation composition of the bioregions and subregions was characterised by overlaying the Random Forest-refined maps with the IBGE (2026) vegetation map (Regiões Fitoecológicas e Outras Áreas; legend field legenda_1) and calculating the proportion of each unit’s total area occupied by each vegetation class. Intersection areas and total unit areas were measured in a Lambert azimuthal equal-area projection on GRS80 centred at 10° S and 40° W.

## Delineation of subregions

Subregions were delineated from the internal floristic structure of each of the three main bioregions. The Hellinger–k-means procedure was applied separately within each bioregion using the main integrated matrix, testing values of k from 1 to 6. A value of *k* = 1 represented an undivided bioregion. To avoid unnecessary subdivision (Yates et al., 2023), cross-validation was used to identify, within each bioregion, the smallest k whose error was within 3% and 5% of the minimum cross-validation error. Spatial coherence and discontinuity were assessed using mean Moran’s *I* and the number of spatially connected components, respectively (‘spdep::poly2nb’). Floristic interpretability was assessed with IndVal, considering both the number and identity of significant indicator taxa in each candidate subregion. The final solution for each bioregion was selected by jointly considering these diagnostics (Appendix S5, Table S5.1).

Although each bioregion was clustered separately, IndVal was applied to each tested partition with *k* ≥ 2. In each run, only the focal bioregion was subdivided, and the other two entered the analysis as whole units. This approach aimed to preserve the floristic identity of each bioregion across hierarchical levels by identifying subregional indicators without disregarding their associations with other bioregions. The selected subdivisions were spatially refined using the previously described Random Forest procedure, restricting predictions to pixels assigned to the corresponding bioregion by the parent model (Appendix S5). Species distribution models were fitted in R 4.5.2 (R Core Team, 2025). Bioregionalisation and occurrence-only analyses were run in R 4.6.1. ChatGPT (GPT-6.2 Sol, OpenAI) was used to assist with R script development and debugging. All outputs were reviewed and verified by the authors.

## Results

### Delineation of bioregions

Of the 669 taxa in the integrated presence–absence matrix, 465 (69.5%) were represented by both observed occurrences and modelled distributions, and 204 (30.5%) by observed occurrences alone. Among the modelled taxa, 49.0% had five or fewer retained occurrences (Table S1.3). The 5% and 3% cross-validation stopping thresholds identified *k* = 2 and *k* = 5, respectively, as the lower and upper bounds of the candidate range (Table 1 and Tables S2.1 and S2.3). The two-group partition primarily separated xeric and relatively humid areas. The three-group partition distinguished an additional unit with intermediate conditions. The k = 4 and k = 5 solutions distinguished additional floristic units (Figure 1). Partitions for k = 6–13 are shown in Figures S2.5–S2.12.

**Figure 1.**
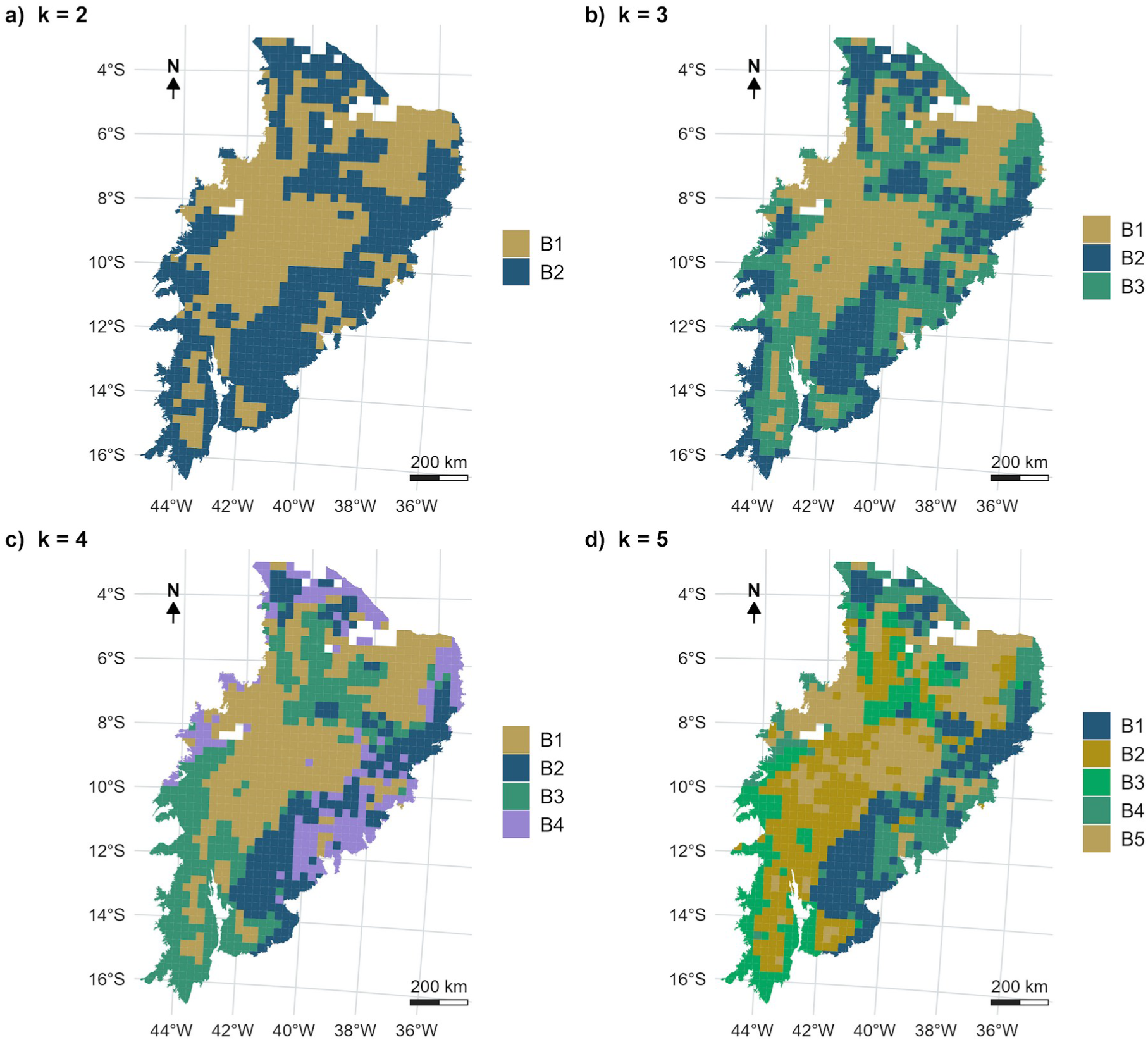
Candidate bryophyte bioregionalisations of the Caatinga Domain in Brazil under the main scenario, based on the integrated presence–absence matrix of 669 taxa, with modelled presence requiring agreement among all three species distribution modelling algorithms. Panels show (a) *k* = 2, (b) *k* = 3, (c) *k* = 4 and (d) *k* = 5. Cross-validation identified this range of candidate partitions, which were subsequently assessed for spatial coherence. White grid cells within the domain had no recorded or modelled presences under the main scenario and were left unclassified. Cluster identifiers and colours apply within each panel. Maps are shown in SIRGAS 2000 / Brazil Polyconic (EPSG:5880).

**Table 1.**
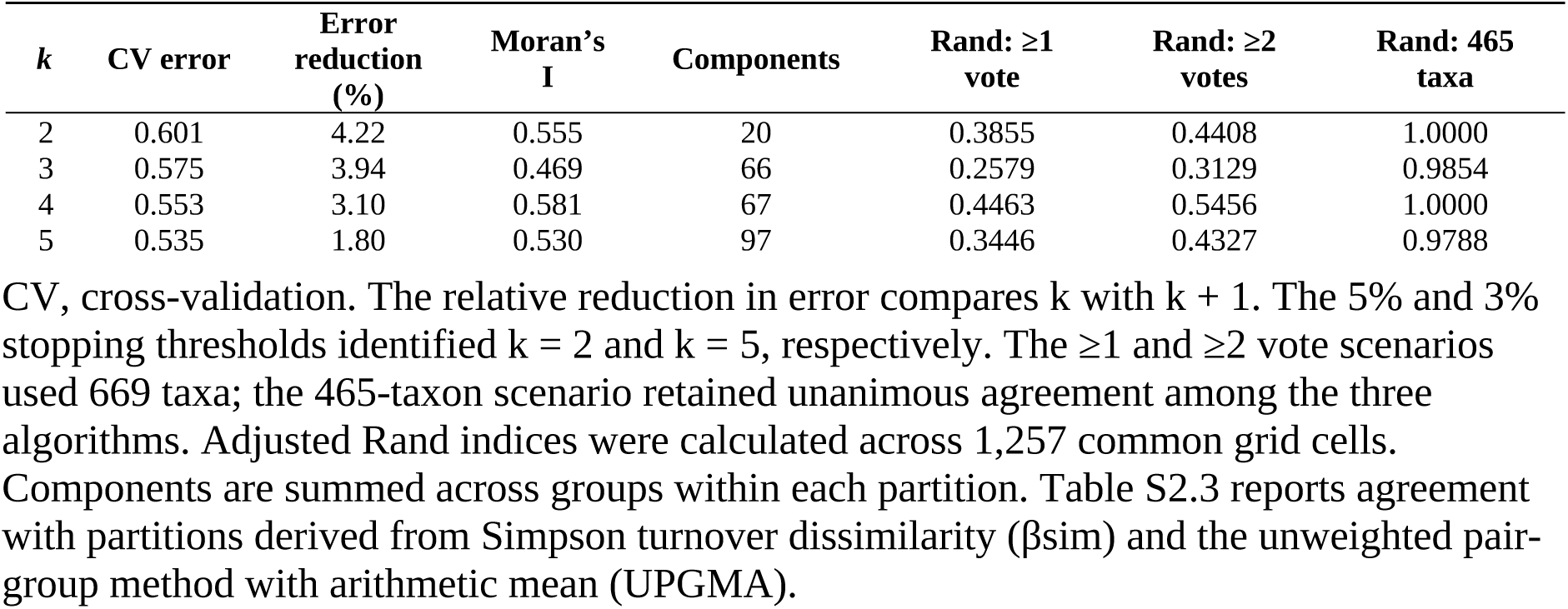
Cross-validation, spatial structure and agreement across candidate bryophyte bioregionalisations of the Caatinga Domain, Brazil. Cross-validation error, relative error reduction, weighted mean Moran’s *I* and the number of spatially connected components refer to the main scenario. The adjusted Rand index compares each alternative partition with the main partition at the same k.

Across the candidate partitions (*k* = 2–5), agreement with the main partition was consistently high when the matrix was restricted to 465 modelled taxa, but lower under consensus thresholds of at least one or at least two votes (Table 1 and Table S2.3). Simpson turnover dissimilarity followed by UPGMA assigned nearly all cells to one cluster at every candidate value of *k*, with each remaining cluster containing a single cell (panel e in Figures S2.1–S2.4; Table S2.3). The number of spatially connected components increased from 20 at *k* = 2 to 66 and 67 at *k* = 3 and *k* = 4, respectively, reaching 97 at *k* = 5 (Table 1). Given the small relative reductions in cross-validation error with further subdivision, the three-group partition was retained as a parsimonious and biogeographically interpretable representation of the main floristic patterns across the Caatinga Domain, distinguishing xeric, mesic and transitional floristic assemblages despite its greater sensitivity to the consensus threshold (Table 1; Figure 1b). All three bioregions exhibited spatially discontinuous distributions, comprising 22, 19 and 25 connected components in B1, B2 and B3, respectively. The xeric bioregion (B1) exhibited greater spatial continuity, with 59.0% of its cells concentrated in a single component, compared with the mesic (B2; 29.9%) and transitional (B3; 37.9%) bioregions (Table S2.2).

Spatial refinement of the bioregions with Random Forest extended the classification to previously unclassified areas (Figure 2a). The model yielded an out-of-bag (OOB) accuracy of 79.4%. Median classification support was 0.768, with an interquartile range of 0.606–0.907 (Figure 2b and Tables S2.4 and S2.5).

**Figure 2.**
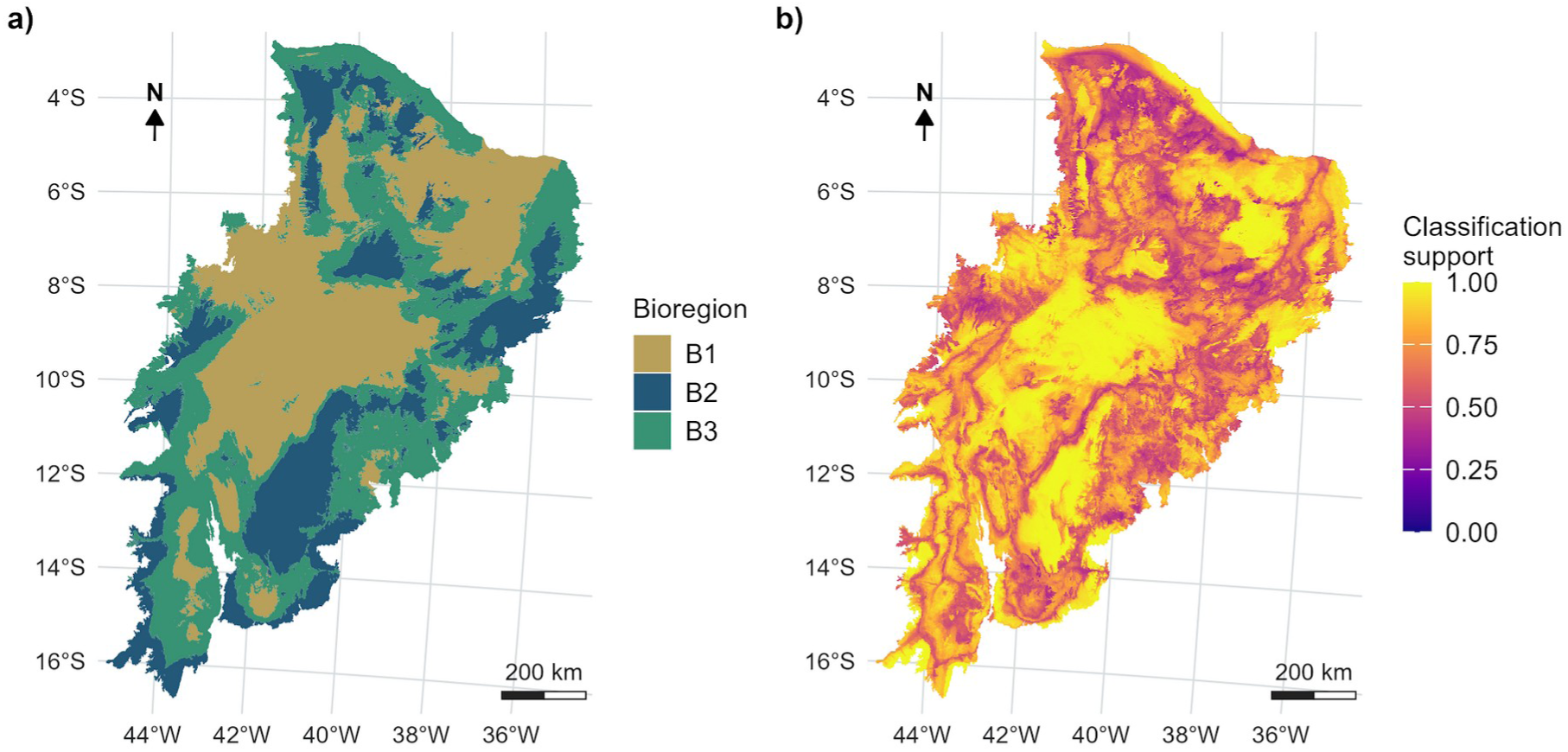
Spatial refinement of the three bryophyte bioregions of the Caatinga Domain using Random Forest. (a) Continuous spatial classification of the three bioregions following refinement of the regionalisation based on the 0.25° grid. (b) Classification support, measured as the maximum predicted class probability at each pixel. The Random Forest achieved an out-of-bag (OOB) accuracy of 79.4%. Maps are shown in SIRGAS 2000 / Brazil Polyconic (EPSG:5880).

### Floristic and environmental characterisation of bioregions

#### Floristic differentiation and environmental patterns of the flora

In the integrated matrix, B2 had the highest taxon richness (644 taxa, 410 restricted to B2), followed by B3 (244 taxa, 17 restricted to B3) and B1 (127 taxa, eight restricted to B1). Median richness per grid cell followed the same pattern (Table S3.5). Of the 322 taxa with significant IndVal associations, 318 were indicators of B2, whereas B1 and B3 each had two. Indicator taxa in B2 showed the highest median specificity and lowest median fidelity, with 59.4% exhibiting specificity ≥ 0.90 and fidelity ≤ 0.25 (Table 2 and Table S3.1).

**Table 2.** The two species with the highest indicator values (IndVal) in each bryophyte bioregion of the Caatinga Domain. Specificity (A) represents the strength of association between a species and a given bioregion, whereas fidelity (B) represents the frequency of occurrence of that species among grid cells (0.25°) within the corresponding bioregion. The table shows only associations that remained significant after Benjamini–Hochberg correction.

| **Bioregion** | **Species** | **IndVal** | **Specificity (A)** | **Fidelity (B)** | **BH-adjusted *p*** |
|---|---|---|---|---|---|
| B1 | *Riccia vitalii* Jovet-Ast | 0.1086 | 0.4430 | 0.2451 | 0.0026 |
| B1 | *Ricciocarpos natans* (L.) Corda | 0.0465 | 0.9130 | 0.0510 | 0.0026 |
| B2 | *Brittonodoxa subpinnata* (Brid.) W.R.Buck, P.E.A.S.Câmara & Carv.-Silva | 0.7413 | 0.8829 | 0.8397 | 0.0026 |
| B2 | *Lejeunea flava* (Sw.) Nees | 0.6643 | 0.9586 | 0.6929 | 0.0026 |
| B3 | *Cronisia fimbriata* (Nees) Whittem. & Bischl. | 0.2118 | 0.4125 | 0.5136 | 0.0159 |
| B3 | *Riccia fruchartii* Steph. | 0.0526 | 0.5341 | 0.0985 | 0.0073 |

IndVal, indicator value; A, specificity; B, fidelity; BH, Benjamini–Hochberg. Only associations that remained significant after BH adjustment are included.

Floristic composition differed significantly among all three bioregions after accounting for sampling effort, based on observed occurrences (253 grid cells, representing 20.1% of the regionalised grid; Table 3 and Table S3.2). Residual spatial autocorrelation was most consistent at distances of up to 40 km (Table S3.7). The global bioregion effect remained significant in the spatially thinned subsample (108 grid cells, LR = 558.72, p = 0.001, 999 PIT-trap resamples, Appendix S3).

**Table 3.** Pairwise multivariate comparisons of floristic composition among the three bryophyte bioregions of the Caatinga Domain based only on observed occurrences and tested using ‘manyglm’. For each comparison, the table reports the numbers of grid cells and taxa, the multivariate likelihood-ratio statistic (LR), the resampling *p*-value and the *p*-value adjusted for multiple comparisons using the Benjamini–Hochberg procedure. Complete taxon-level results are provided in Table S3.3.

| **Comparison** | **Grid cells** | **Taxa** | **Multivariate LR** | ***p*** | **BH-adjusted *p*** |
|---|---|---|---|---|---|
| B1 × B2 | 176 | 645 | 615.87 | 0.001 | 0.0015 |
| B1 × B3 | 134 | 224 | 405.20 | 0.001 | 0.0015 |
| B2 × B3 | 196 | 656 | 642.59 | 0.002 | 0.0020 |

LR, likelihood-ratio statistic; BH, Benjamini–Hochberg. Grid cells are 0.25°. The p-values were calculated using 999 probability integral transform trap (PIT-trap) resamples.

The 121 genera spanned a wide range of positions and breadths along the aridity gradient, comprising 31 specialist-like, 59 intermediate and 31 generalist-like genera. Narrow aridity breadths occurred under both xeric (*Cyathodium*) and humid (*Lepidozia*) conditions (Figure 3 and Tables S3.4 and S3.6).

**Figure 3.**
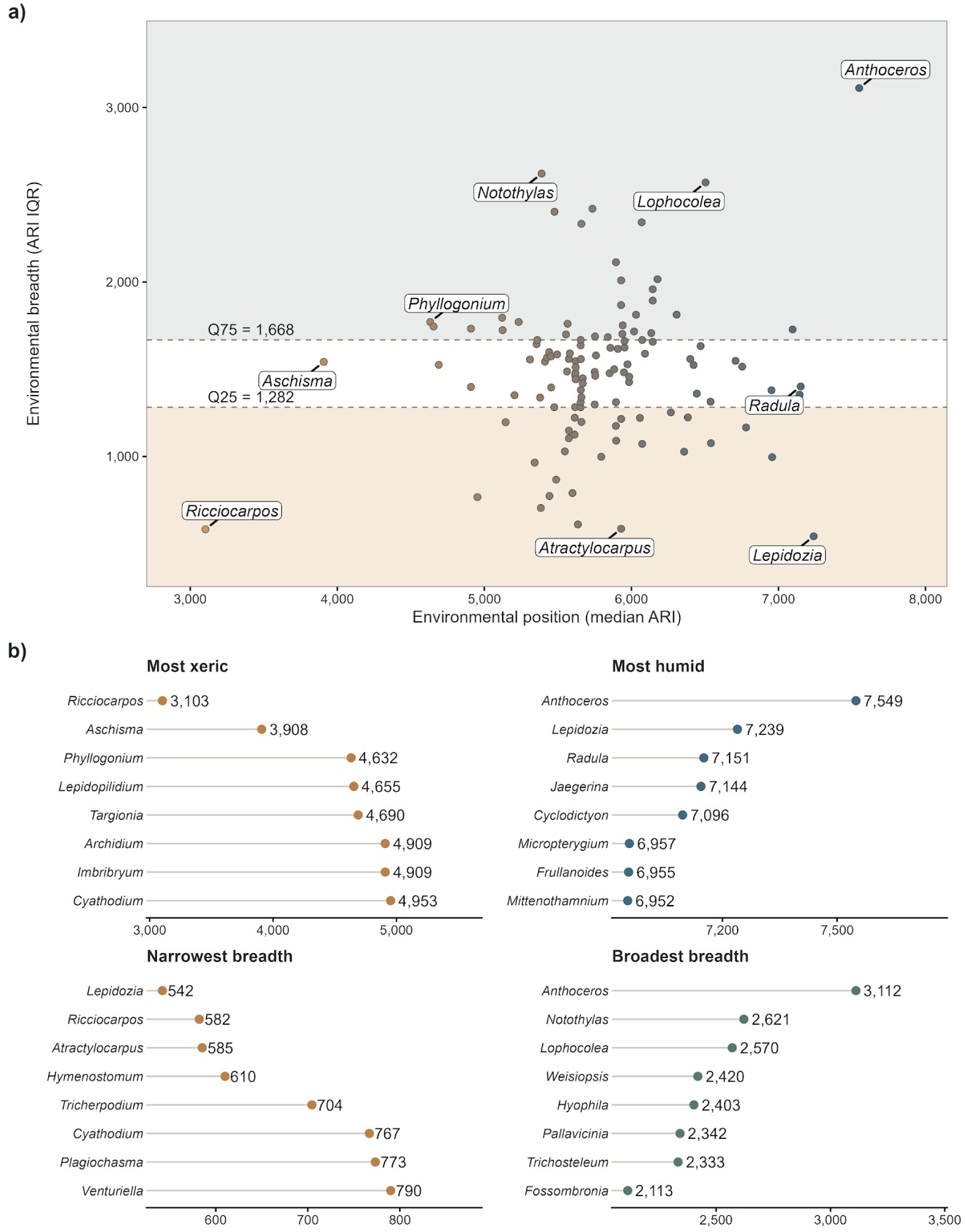
Environmental position and breadth of bryophyte genera along the aridity gradient of the Caatinga Domain. (a) Median aridity index (ARI) and its interquartile range (IQR) for genera occurring in at least 10 grid cells (0.25°). ARI represents the precipitation-to-reference-evapotranspiration ratio multiplied by 10,000, with higher values indicating more humid conditions. Dashed lines delimit specialist-like, intermediate and generalist-like classes based on the quartiles of genus-level IQRs. Labels identify the three genera at each extreme of both rankings. (b) The eight genera at each extreme of the environmental position and breadth rankings.

#### Environmental differentiation and floristic–environmental relationships

All seven environmental variables exhibited strong positive spatial autocorrelation (Moran’s *I* = 0.812–0.975; Table S4.1). The three bioregions were partially separated in the three-dimensional NMDS ordination (stress = 0.168). ELV and ARI showed the strongest associations with the floristic ordination (R² = 0.470 and 0.434, respectively), followed by BIO2 (0.362), BIO19 (0.323), BIO15 (0.298), BIO4 (0.214) and CLD (0.160) (Figures 4 and S4.1; Table S4.1).

**Figure 4.**
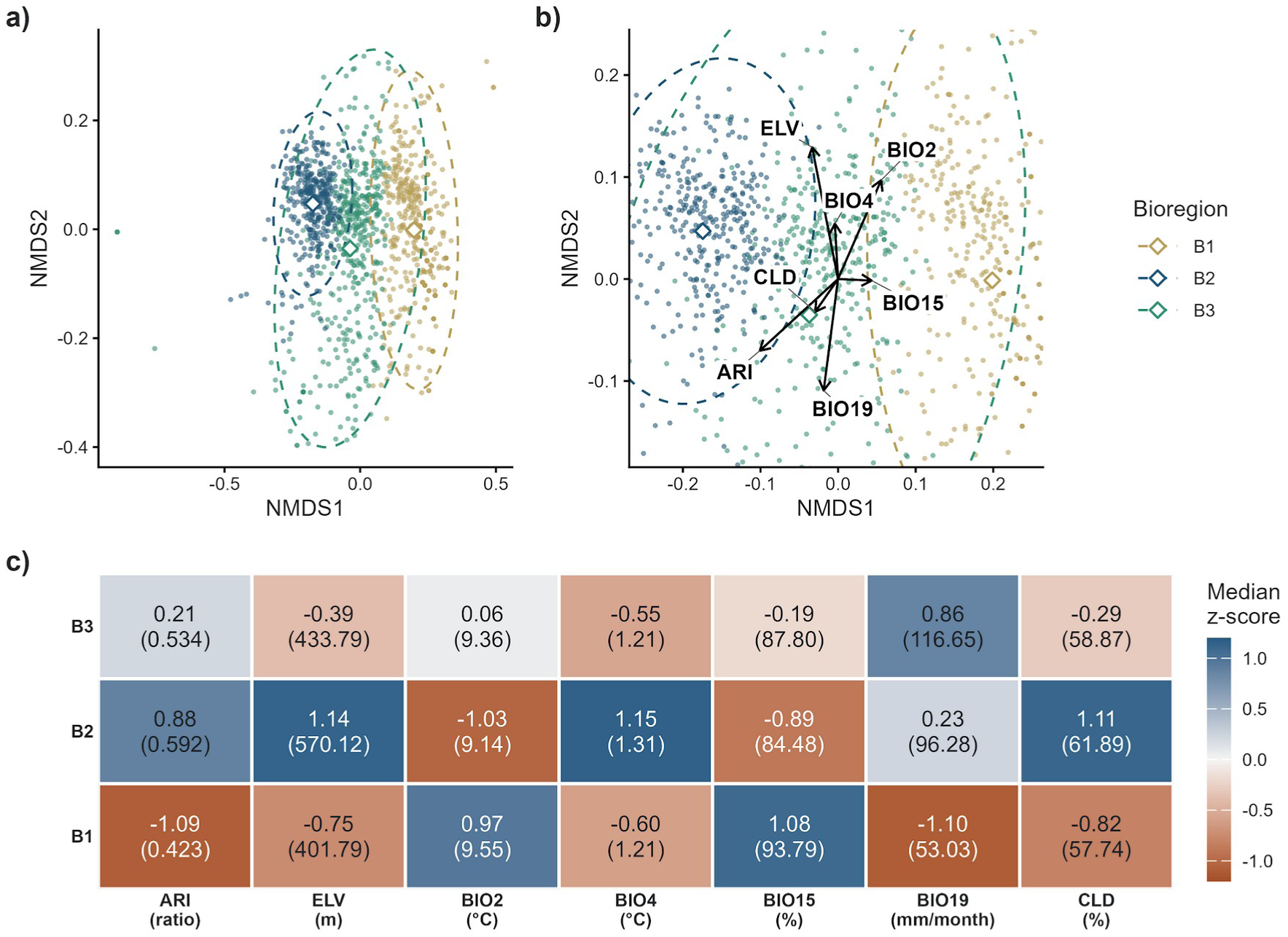
Floristic and environmental characterisation of the three bryophyte bioregions of the Caatinga Domain. (a) Projection of the three-dimensional non-metric multidimensional scaling (NMDS) onto the first two axes (stress = 0.168). (b) Enlarged ordination showing grid cells, descriptive ellipses, centroids (open diamonds) and fitted environmental vectors. *R*² values refer to the full three-dimensional ordination. (c) Standardised regional medians (z-scores), with unstandardised medians in parentheses. ARI, aridity index; ELV, elevation; BIO2, mean diurnal temperature range; BIO4, temperature seasonality; BIO15, precipitation seasonality; BIO19, mean monthly precipitation of the coldest quarter; CLD, mean annual cloud frequency.

B1 was characterised by more xeric conditions, greater precipitation seasonality and a wider diurnal temperature range. B2 was relatively humid, with lower precipitation seasonality and higher elevation. B3 had intermediate environmental conditions and the highest regional median for mean monthly precipitation of the coldest quarter (BIO19) (Figure 4 and Table S4.2). The proportion of xerophytic Caatinga vegetation decreased from B1 (85.2%) to B3 (56.9%) and B2 (37.8%). The mesic bioregion also encompassed the largest proportions of vegetation contact zones (33.5%) and seasonal deciduous (16.3%) and semideciduous forests (5.5%) (Table S4.3).

## Delineation of subregions

The analysis of internal floristic structure supported subdivision only within B2 (*k* = 5). B1 and B3 were retained as single units given the low numbers of indicator taxa in their candidate subregions (Table S5.1 and Figure S5.1). The five-group partition of B2 satisfied both cross-validation tolerances and retained at least 22 significant indicator taxa per subregion (Tables S5.1 and S5.2). The final hierarchical scheme thus comprised seven units: B1, B2.1–B2.5 and B3 (Figure 5). Random Forest refinement of the B2 subregions yielded an OOB accuracy of 85.3% and a median conditional classification support of 0.827, with an interquartile range of 0.667–0.952 (Tables S5.3 and S5.5). Variation in the aridity index across the seven units is presented in Table S5.4 and Figure S5.2.

**Figure 5.**
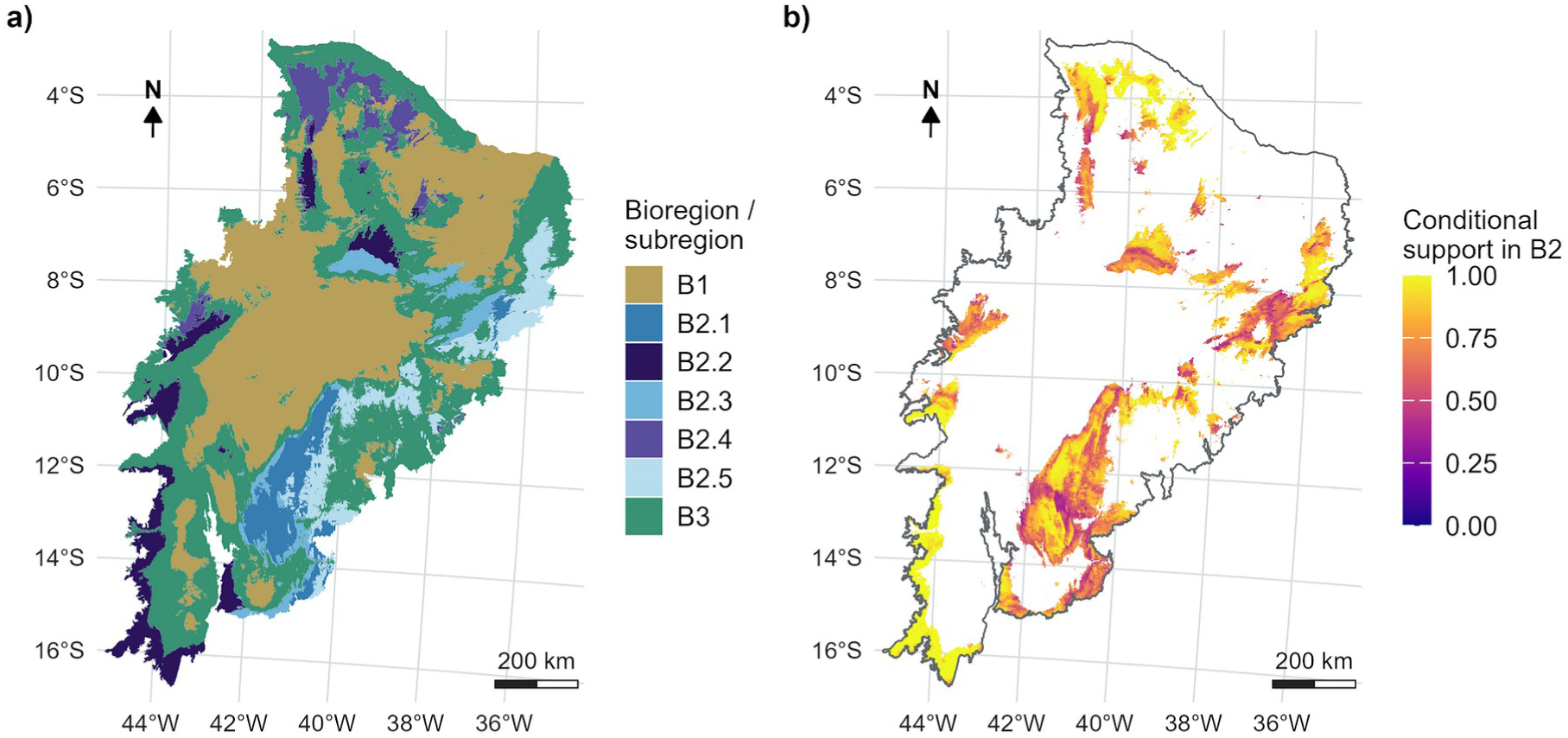
Spatial refinement of bryophyte bioregions and subregions in the Caatinga Domain. (a) Final classification of B1, B3 and the five subregions of B2 (B2.1–B2.5), with colours ranging from light blue to dark purple in order of increasing median aridity index. (b) Conditional classification support within B2, expressed as the maximum predicted probability among its five subregions. The grey line indicates the domain boundary. Maps use SIRGAS 2000 / Brazil Polyconic (EPSG:5880).

## Discussion

### Ecological–floristic differentiation among bryophyte bioregions

The three bioregions differ in species composition after accounting for sampling effort and occupy different positions along environmental gradients and within the phytogeographic mosaic of the Caatinga Domain. Aridity and elevation showed the strongest associations with floristic structure, consistent with previous findings on the environmental correlates of bryophyte richness and composition in the domain (Marmo & Silva, 2025).

#### B1 – Xeric Caatinga

B1 forms the xeric core of the regionalisation and extends across large parts of the semi-arid interior. It is characterised by greater precipitation seasonality and a bryophyte flora predominantly associated with dry conditions. Its greater spatial continuity and the predominance of xerophytic Caatinga vegetation reflect the spatial expression of semi-arid conditions across the domain. B1 broadly corresponds geographically to the major depressions and inland areas identified in earlier regionalisations of the Caatinga Domain, suggesting that aridity is also an important axis of floristic differentiation for bryophytes (Moro et al., 2024; Silva & Souza, 2018).

Among the principal floristic elements of B1 are the thalloid liverworts *Riccia wainionis* Steph., *R. squamata* Nees, *R. vitalii* Jovet-Ast and *Cronisia weddellii* (Mont.) Grolle. Members of Marchantiales, especially species of *Riccia*, occur frequently on soils and rocks in seasonally dry environments. Ecological strategies documented in *Riccia* include desiccation tolerance and short life cycles synchronised with periods of water availability (Levins et al., 2025). This composition is consistent with findings from surveys of Caatinga vegetation in Bahia, where generalist and xerophilous taxa dominated the bryophyte flora (Bastos et al., 1998).

#### B2 – Mesic Caatinga Mosaics

B2 encompasses relatively humid areas at higher elevations, where precipitation is less seasonal. In contrast to B1, it encompasses a more heterogeneous vegetation mosaic, with a lower proportion of xerophytic Caatinga vegetation and greater representation of vegetation contact zones and seasonal deciduous and semideciduous forests. This vegetation mosaic is consistent with the phytogeographic heterogeneity documented for the domain (Moro et al., 2024; Silva & Souza, 2018).

Nearly all significant indicator taxa were associated with B2. Indicators with higher specificity included pleurocarpous mosses and leafy liverworts such as *Brittonodoxa subpinnata* (Brid.) W.R.Buck, P.E.A.S.Câmara & Carv.-Silva, *Lejeunea flava* (Sw.) Nees, *Frullania kunzei* (Lehm. & Lindenb.) Lehm. & Lindenb. and *Isopterygium tenerum* (Sw.) Mitt. Greater water availability can favour pleurocarpous mosses, and leafy liverworts are particularly diverse in tropical wet forests, where they form a substantial part of epiphytic communities. Water availability on substrates occupied by epiphytes depends strongly on atmospheric humidity (Gradstein et al., 2001; Valdevino et al., 2002). *B. subpinnata* is widespread in mesic to humid forests (Evangelista-dos-Santos & Valente, 2023), and *I. tenerum* has been recorded in montane and gallery forests (Aquino et al., 2015; Valdevino et al., 2002). B2 also includes indicator species with high fidelity but lower specificity, such as *Octoblepharum albidum* Hedw., *Entodontopsis leucostega* (Brid.) W.R.Buck & Ireland, *Frullania ericoides* (Nees) Mont. and *Calymperes palisotii* Schwägr. These species occur in both dry vegetation and humid forests (Bastos et al., 1998; Batista et al., 2018). Morphological traits associated with water retention and reduced water loss contribute to the persistence of bryophytes in xeric habitats (Silva & Germano, 2013).

This concentration of indicator taxa coincided with greater regional and cell-level richness and a larger number of taxa restricted to the bioregion, despite its smaller number of grid cells. Most of its indicator taxa exhibited high specificity but low fidelity, indicating strong regional associations combined with low estimated occupancy within the bioregion. Environmental heterogeneity favours greater species richness by providing habitats for taxa with contrasting ecological requirements (Stein et al., 2014). In the Caatinga Domain, this relationship is illustrated by the high richness and floristic differentiation of bryophyte assemblages among vegetation types and habitats in the Chapada Diamantina (Valente et al., 2013, 2017). This internal floristic differentiation is reflected in its subdivision into five subregions.

B2.1 – Chapada Diamantina and Southern Sertão Forests and Ecotones. Most of this subregion lies in Bahia, encompassing sectors of the Chapada Diamantina and the southern Sertão. It is characterised by high environmental heterogeneity, with ecotones and seasonal forests especially well represented. Its indicator species include *Schlotheimia rugifolia* (Hook.) Schwägr., *Campylopus filifolius* (Hornsch.) Mitt. and *Sphagnum perichaetiale* Hampe.

B2.2 – São Francisco–Cariri–Piauí Seasonal Forests. The largest of the five subregions has a spatially discontinuous distribution, encompassing sectors of western and north-central Bahia, northern Minas Gerais, the Cariri region of Ceará and parts of Piauí. Seasonal deciduous forests and ecotones characterise the landscape of this subregion, which is the most mesic within B2. Indicator species with high fidelity include *Fissidens pellucidus* Hornsch., *Schiffneriolejeunea polycarpa* (Nees) Gradst. and *Plagiochila raddiana* Lindenb.

B2.3 – Araripe and Southern Sertão Depression Caatingas. The smallest of the five subregions occurs mainly in the semi-arid interior of Pernambuco, Paraíba and southern Ceará, with extensions into inland Bahia. Xerophytic Caatinga vegetation dominates the landscape, interspersed with extensive vegetation contact zones and smaller areas of seasonal forests, vegetation refuges and savannas. It is the second most xeric subregion within B2. Its indicator species include *Pseudocryphaea domingensis* (Spreng.) W.R.Buck, *Chryso-hypnum diminutivum* (Hampe) W.R.Buck and *Bryum arachnoideum* Müll.Hal.

B2.4 – Northern Sertão–Ibiapaba Caatingas and Humid Montane Enclaves. This subregion is concentrated in Ceará and extends into Piauí, spanning inland depressions, mountain ranges and humid montane enclaves (brejos de altitude). Xerophytic Caatinga vegetation dominates the landscape, interspersed with vegetation contact zones and patches of ombrophilous and seasonal forests associated with mountain ranges. It is the second most mesic subregion within B2. Its indicator species include *Weisiopsis bahiensis* (Müll.Hal.) Broth., *Syrrhopodon gardneri* (Hook.) Schwägr. and *Cheilolejeunea acutangula* (Nees) Grolle.

B2.5 – Borborema and Inland Bahia Caatingas and Ecotones. The most xeric of the five B2 subregions forms a broad eastern belt extending from the Borborema and Agreste of Paraíba and Pernambuco into inland Bahia, with smaller extensions into Alagoas and Sergipe. Xerophytic Caatinga vegetation predominates, interspersed with extensive ecotones and enclaves. Indicator species with relatively high fidelity include *Groutiella tumidula* (Mitt.) Vitt, *Syrrhopodon incompletus* Schwägr. and *Henicodium geniculatum* (Mitt.) W.R.Buck.

#### B3 – Transitional Caatinga Mosaics

B3 occupies an intermediate position along most environmental gradients and is distinguished by higher precipitation in the coldest quarter. Its transitional character is also reflected in its vegetation composition, with xerophytic Caatinga vegetation predominating but with greater representation of vegetation contact zones and seasonal forests than in B1. Its distribution includes sectors of the Chapada Diamantina and adjacent areas in Bahia, as well as sectors of Ibiapaba and Cariri in Ceará. These sectors coincide with areas of high environmental and floristic heterogeneity identified in earlier regionalisations of the Caatinga Domain, which recognised the Chapada Diamantina, Ibiapaba and Araripe as important features of biogeographic differentiation (Moro et al., 2016, 2024; Silva & Souza, 2018).

Most taxa in B3 were shared with other bioregions, and its two indicator species exhibited relatively low specificity. Together with its intermediate environmental position, these patterns are consistent with a transitional floristic composition. *Cronisia fimbriata* (Nees) Whittem. & Bischl. is characteristic of exposed soils and rocks in dry areas. *Riccia fruchartii* Steph. occurs on bare, exposed soils, including sandy, granitic and basaltic substrates, as well as along drainage margins (Bischler-Causse et al., 2005).

### Dispersal potential, environmental associations and biogeographic implications

The spatial coherence of bioregions depends on the scale of analysis, environmental heterogeneity and spatial patterns of species turnover (Divíšek et al., 2016). The recurrence of similar climatic and vegetation conditions in geographically separated areas may contribute to the emergence of spatially discontinuous biogeographic units (Kreft & Jetz, 2010). This spatial configuration is particularly relevant to bryophytes, whose occurrence is closely associated with local ecological conditions (Mateo et al., 2013). Although their propagules can reach distant sites (Barbé et al., 2016), arrival alone does not ensure population establishment (Vanderpoorten et al., 2019), which also depends on water availability, microclimate and substrate characteristics (Löbel & Rydin, 2010). In this context, the spatial discontinuity of the delineated bioregions is consistent with the interplay between dispersal and environmental filtering (Batista et al., 2021; Tiselius et al., 2019), although the relative contributions of these processes remain to be tested directly.

Variation in environmental associations was also evident in the positions and breadths of genera along the aridity gradient (Figure 3 and Table S3.4). Narrow breadths occurred under both relatively xeric regional conditions, as in *Cyathodium*, and mesic conditions, as in *Lepidozia*, whereas other genera spanned a broader range of aridity conditions. The relative importance of macroclimatic and microenvironmental conditions in structuring bryophyte assemblages varies with spatial scale (Hurtado et al., 2025; Mota de Oliveira & ter Steege, 2015). Thus, association with regionally xeric conditions does not necessarily imply occupation of dry microhabitats, as illustrated by the occurrence of *Cyathodium cavernarum* in moist, shaded microhabitats in seasonally dry ecosystems (Fernandes et al., 2021). These relatively specialist-like and generalist-like regional distributions highlight the importance of considering both taxon-specific ecological characteristics (Li et al., 2023) and the spatial scale of environmental associations when interpreting the biogeographic organisation of bryophytes.

The contrasting vegetation mosaics encompassed by the bryophyte bioregions highlight the potential role of vegetation structure in their floristic differentiation. Mateo et al. (2013) found strong spatial correspondence between bryophyte bioregions and major vegetation units in Europe. In the Caatinga Domain, Marmo et al. (2025) found significant differences in bryophyte composition among vegetation types. Such patterns may arise from responses to environmental gradients shared with other plant groups as well as the effects of vegetation structure on microclimatic conditions and substrate availability.

Earlier regionalisations and phytogeographical studies of the Caatinga Domain applied different approaches to characterise vascular plant assemblages, including floristic composition, species abundance, geomorphology and endemism (Moro et al., 2016, 2024; Silva & Souza, 2018, 2022). Spatial discontinuity is not restricted to bryophyte bioregions: Silva & Souza (2022) reported more geographically disjunct subregions when the Caatinga woody flora was regionalised using presence–absence rather than abundance data. Differences in spatial configuration among regionalisations may therefore partly reflect methodological choices. Plant groups may also respond differently to environmental gradients and landscape history because their biological traits influence dispersal, establishment and persistence. By distinguishing a more spatially continuous xeric core and geographically discontinuous mesic and transitional mosaics, the bryophyte regionalisation adds a complementary floristic perspective to the biogeographic patterns previously described for the Caatinga Domain. These findings highlight the contribution of including different taxonomic groups to a more comprehensive biogeographic characterisation of tropical dry environments.

### Bioregionalisation under incomplete sampling: challenges and applications

The floristic comparison based on observed occurrences covered only about 20% of the cells used for clustering. Sampling completeness is particularly important in bioregionalisation studies because the availability and provenance of the data can influence how biogeographic units are delineated and interpreted (Azevedo et al., 2026). Bryophyte records in the Caatinga Domain are concentrated near roads and urban centres (Marmo & Silva, 2025), and bryological surveys have historically favoured humid environments, leaving xeric habitats comparatively underexplored (Oliveira et al., 2019; Marline et al., 2025). Although relatively humid conditions favour bryophyte richness (Valente et al., 2013; Marmo & Silva, 2025), uneven sampling of humid and xeric environments may accentuate floristic contrasts among bioregions. The effects of these biases can persist in modelled distributions, whose reliability depends on sample size (Maitner et al., 2026), the environmental representativeness of calibration records (Meyer et al., 2015) and the taxonomic and geographic quality of occurrence records. Furthermore, the use of the same environmental predictors for distribution modelling and bioregion characterisation means that floristic–environmental associations do not constitute independent evidence of environmental filtering.

Despite these limitations, species distribution modelling offers an alternative to mitigate the effects of uneven sampling (Hespanhol et al., 2015). By integrating observed occurrences and modelled distributions, our approach enabled the characterisation of floristic structure beyond sampled areas. Floristic differentiation among the three bioregions persisted when modelled presences were excluded and sampling effort was accounted for, although the observed occurrences also contributed to their delineation. This strategy could be particularly useful in biogeographic investigations of groups with substantial gaps in knowledge of their distributions, such as bryophytes and lichens (Mallen-Cooper et al., 2023), ferns and lycophytes (Almeida & Salino, 2016), and fungi (Hao et al., 2021).

The resulting bioregion map provides a spatial framework for targeting floristic surveys in undersampled areas (Butler & Sanderson, 2022), particularly to assess floristic similarities among geographically disjunct sectors of the same bioregion. Bioregionalisations can also support conservation assessments (Lucresia et al., 2025) and help prioritise areas for biodiversity protection when combined with information on threats and other ecological attributes (Ondei et al., 2019). In the Caatinga Domain, the delineated bioregions could be used to assess the representativeness of bryophyte assemblages within the existing network of protected areas. A map of the current biogeographic structure provides a baseline for investigating historical processes associated with species distributions (Kreft & Jetz, 2010) and for assessing how the spatial organisation of the bioregions may change under future climate scenarios (Minev-Benzecry & Daru, 2024).

## Conclusions

The regionalisation of the bryophyte flora of the Caatinga Domain revealed three floristically distinct and spatially discontinuous bioregions, with elevation and aridity showing the strongest associations with floristic structure. The subdivision of the mesic bioregion into five subregions revealed further floristic heterogeneity. These findings support our hypothesis that distinct bioregions associated with environmental gradients can emerge despite the high dispersal potential of bryophytes. These patterns complement earlier regionalisations of the domain and highlight the importance of incorporating overlooked taxonomic groups into the biogeographic characterisation of tropical dry environments. Despite the limitations imposed by undersampling, integrating occurrence records and modelled distributions made it possible to identify this structure. The resulting regionalisation provides a spatial framework for testing these biogeographic patterns through future surveys, particularly in undersampled areas.

## Acknowledgements

This study was financed in part by the Coordenação de Aperfeiçoamento de Pessoal de Nível Superior – Brasil (CAPES) – Finance Code 001, through a scholarship granted under process number 88887.132705/2025-00. We also acknowledge the support of the Programa de Pesquisa em Biodiversidade (PPBio), through the Rede de Avaliação da Biodiversidade, Ecologia e Evolução da Caatinga (RABECA), funded by the Conselho Nacional de Desenvolvimento Científico e Tecnológico (CNPq; grant 441209/2023-8).

## Conflict of Interest Statement

The authors declare no conflicts of interest.

## Author Contributions

Jhonyd Jhonata de Oliveira Marmo: Conceptualization, Methodology, Formal analysis, Investigation, Data curation, Software, Validation, Visualization, Writing – original draft, Writing – review & editing, Project administration.

Jailton Venilson Ferreira da Silva: Data curation.

Hermeson Cassiano de Oliveira: Conceptualization, Data curation, Supervision, Resources.

Yeison Jaroc Lombo-Sanchez: Conceptualization, Methodology.

Mércia Patrícia Pereira Silva: Conceptualization, Methodology, Validation, Writing – original draft, Writing – review & editing, Supervision, Funding acquisition, Resources, Project administration.

## Data Accessibility Statement

The bryophyte occurrence dataset compiled by Marmo et al. (2026) is available in Figshare (https://doi.org/10.6084/m9.figshare.30924656.v3). The integrated occurrence data, analysis matrices, environmental and spatial inputs, ensemble vote rasters, reference results, bioregionalisation layers and R code used in this study are archived in a separate Figshare record that is not yet publicly available. Supplementary tables and figures are provided in the Supporting Information.

## Notes

### Competing Interest Statement

The authors have declared no competing interest.

