## Supporting Information - Appendices S1-S5 for "Bryophyte bioregionalisation reveals spatially complex floristic structure in an undersampled tropical dry domain"

#### Appendix S1 Floristic data and species distribution modelling

We combined previously validated occurrence records from Marmo et al. (2026) with records from two subsequent floristic surveys that we conducted. These records were used to fit species distribution models and to retain confirmed presences in the floristic matrix. The combined occurrence file contained 14,657 rows. After validation of fields and coordinates, 14,608 rows remained. Deduplication by taxon and coordinate yielded 6,446 unique taxon–location records for 669 taxa, including infraspecific taxa. The occurrence records used in the analyses are archived as data/observed/Database.csv in Caatinga_Bryophyte_Reproducibility_v7.zip.

##### Occurrence processing and model calibration

The occurrence file was prefiltered to the Caatinga Domain plus 3 km. For modelling, occurrences were spatially thinned at 1 km using spThin. The largest retained set across 10 replicates was selected for each taxon. Occurrences were then restricted to pixels with complete predictor coverage and reduced to one occurrence per taxon per 30-arcsecond environmental pixel. At least two retained occurrences were required to fit a model.

The environmental calibration domain comprised the Caatinga Domain and a 25 km buffer. Predictors were aligned to the BIO2 raster at 30 arcseconds, with bilinear resampling where required. Standardisation used the mean and standard deviation of pixels with complete coverage across the calibration domain. Taxon-specific background pixels were drawn within 100 km of the retained occurrences, constrained to the calibration domain and capped at 10,000 pixels.

##### Algorithms and ensemble construction

Models were fitted using S4DM v0.0.2 under R 4.5.2. The three algorithms were Maxnet, kernel density estimation for both presence and background densities (KDE/KDE), and relative unconstrained least-squares importance fitting (ruLSIF). Each continuous prediction was thresholded at the fifth percentile of fitted values at the training occurrences. The three binary predictions were summed to produce vote counts from zero to three. Modelled presences in the main regionalisation required unanimous agreement. Alternative thresholds of at least one and at least two votes were used for the sensitivity analysis.

Training sensitivity, specificity, accuracy and the true skill statistic were calculated as diagnostics on the fitting data. The modelling audit reports the number of occurrences used in each fit and the outcome for each taxon (Table S1.3). Eight degenerate Maxnet predictions were excluded after manual inspection of the modelling outputs. These taxa were retained using observed occurrences only (Tables S1.1 and S1.3).

**Table S1.1. Modelling outcomes for the 669 bryophyte taxa and their treatment in the integrated matrix.**

| Modelling outcome | Taxa | Data in the integrated matrix |
| --- | ---: | --- |
| Valid ensemble | 465 | Observed occurrences and modelled presences |
| Insufficient sample size | 162 | Observed occurrences |
| Model fitting or prediction error | 34 | Observed occurrences |
| Degenerate Maxnet prediction | 8 | Observed occurrences |

#### Species distribution modelling checklist

This checklist follows Feng et al. (2019, Table 1) and distinguishes the procedures performed from those not undertaken. It identifies unavailable metadata, including record-level coordinate uncertainty (item A6-3).

| Reporting item | Location or specification |
| --- | --- |
| A1 — Occurrence sources | We reused the validated compilation of Marmo et al. (2026) as secondary data and added records from two floristic surveys that we subsequently conducted. The original compilation combined field inventories, herbarium records and published surveys. Validation of its Caatinga occurrences is described by Marmo et al. (2025). |
| A2 — Dataset identification | Baseline compilation: Figshare version 3 (https://doi.org/10.6084/m9.figshare.30924656.v3). Two later floristic surveys were added to Database.csv. A join by taxon and coordinates rounded to seven decimal places linked 6,382 of 6,446 unique combinations to the baseline (99.0%). The join did not identify the individual sources of the 64 unmatched combinations. |
| A3 — Record types | The baseline includes field inventories, herbarium records and published floristic inventories. At least one record, catalogue, institution or collection identifier was available for 5,158 combinations linked to the baseline. The two later surveys supplied additional field records. A complete record-level breakdown by basis of record was unavailable. |
| A4 — Geographic coverage | Caatinga Domain and a 3 km external buffer (prefiltered occurrence file). See Appendix S1. |
| A5 — Occurrence dates | The baseline study reports that its field surveys took place from September 2021 to December 2023 (Marmo et al., 2025). The two additional surveys were conducted later. Their dates and the full collection-date range could not be established from Database.csv. No temporal filter was applied. |
| A6-1 — Duplicate locations | Duplicate taxon–coordinate combinations were removed (6,446 unique taxon–location records). After spatial thinning, one occurrence per taxon per environmental pixel was retained. |
| A6-2 — Data screening | Missing taxon names and invalid or non-finite coordinates were excluded; decimal separators were harmonised. Modelling records were restricted to pixels with complete predictors. No additional automated environmental-outlier test was implemented. |
| A6-3 — Coordinate uncertainty | The baseline study used GPS coordinates in SIRGAS 2000 for its field surveys (Marmo et al., 2025). Record-level positional uncertainty was unavailable in Database.csv and the baseline Raw Data sheet. No coordinate-uncertainty threshold was applied in run.R. |
| A7-1 — Sampling bias | Spatial thinning at 1 km was applied by taxon; the largest retained set across 10 replicates was selected. Models supplemented the observed records in the regionalisation. |
| A7-2 — Spatial dependence | The same thinning and one-record-per-pixel rule reduced local redundancy. Residual spatial autocorrelation of occurrences was not formally quantified for each taxon. |
| B1 — Predictor sources | CHELSA v2.1 (Karger et al., 2021), EarthEnv cloud data (Wilson & Jetz, 2016), Global Aridity Index v3.1 (Zomer et al., 2022) and Copernicus DEM GLO-30 (ESA, 2022). See Table S1.2. |
| B2 — Product identification | The archived bioclimatic rasters retain the CHELSA_bio1–bio19_1981-2010_V.2.1 layer identifiers. EarthEnv inputs retain MODCF_meanannual and MODCF_intraannualSD (Global 1-km Cloud Frequency v1). The inputs also include Global Aridity Index v3.1 (awi_pm_sr_yr) and Copernicus DEM GLO-30. Download dates, the exact GLO-30 release and the original identifier for the vapour pressure deficit raster remain undocumented. |
| B3 — Spatial grain | All seven predictors were aligned to the BIO2 grid at 30 arcseconds; bilinear interpolation was used for reprojection or resampling where required. Native GLO-30 is 1 arcsecond; the other source products are approximately 1 km. |

| Reporting item | Location or specification |
| --- | --- |
| B4 — Environmental reference periods | Reference periods were 1981–2010 for the CHELSA bioclimatic rasters, as verified from archived layer names, 2000–2014 for EarthEnv cloud frequency and 1970–2000 for aridity. GLO-30 derives primarily from acquisitions in 2011–2015. The reference period of the vapour pressure deficit file could not be verified independently from its archived metadata. |
| C1 — Calibration extent | Caatinga Domain plus 25 km; taxon-specific background restricted to the intersection of this domain with 100 km buffers around retained occurrences. |
| C2 — Background sample size | A maximum of 10,000 background pixels per taxon; all available pixels were used when fewer were available after extraction. Taxon-level counts are in Table S1.3. |
| C3 — Background selection | S4DM::get_env_bg (width = 100000, standardize = FALSE); duplicate background cells removed when cell identifiers were returned; random sampling without replacement when the number exceeded 10,000. Seed: 42 plus the alphabetical taxon index. |
| C4 — Predictor screening | 24 candidates; 10,000 background points; pairwise Spearman $\lvert\rho\rvert \geq 0.70$, ecological relevance and VIF $< 10$. Seven predictors retained: ARI, BIO2, BIO4, BIO15, BIO19, CLD and ELV. See Tables S1.2, S1.4 and S1.5. |
| C5 — Modelling methods | Maxnet, relative unconstrained least-squares importance fitting (ruLSIF) and kernel density estimation for both presence and background densities (KDE/KDE). See Maitner et al. (2026). |
| C6 — Software environment | R 4.5.2 and S4DM 0.0.2 were used for the original modelling. The full session and dependency versions are archived in reference/original_runs/session_info_species_distribution_modelling.txt and reference/S1/original_package_versions.csv. The run.R script saves session-info.txt for each execution. |
| C7 — Model settings | S4DM::fit_density_ratio(method = "maxnet" or "rulsif"); S4DM::fit_plug_and_play(method = NULL, presence_method = "kde", background_method = "kde", bootstrap = "none"). Other arguments were left at package defaults. Minimum two retained occurrences; predictors standardised using domain-wide means and standard deviations of complete pixels. No separate tuning grid is implemented. |
| D1 — Diagnostic measures | Training sensitivity, background-based specificity, accuracy and true skill statistic (TSS); see Table S1.3. These are calibration diagnostics, not independent estimates of predictive performance. |
| D2 — Diagnostic threshold | For each taxon and algorithm, the fifth percentile of predicted values at training presences (R quantile type 7) was used to calculate the binary diagnostics. No performance-score cutoff was used as an automated retention rule; degenerate Maxnet outputs were identified by manual inspection. |
| D3 — Diagnostic dataset | Retained training occurrences and the taxon-specific background used to fit the models. No independent holdout or cross-validation was used for the individual SDMs. |
| D4 — Prediction representation | Continuous relative occurrence rate (ROR) surfaces projected at 30 arcseconds; per-algorithm binary GeoTIFFs and a 0–3 vote raster. A mean of normalised continuous ROR surfaces was also calculated by run.R but was not used in the regionalisation. |
| D5 — Binary classification | Pixels at or above the algorithm-specific fifth-percentile threshold were classified as predicted presence. Binary votes were summed; unanimity was required in the main scenario, with ≥1 and ≥2 votes used in sensitivity analyses. |
| D6 — Environmental novelty | Not quantified. No separate environmental-novelty analysis was performed; projection extends beyond the taxon-specific calibration background within the buffered domain. |
| D7 — Correlation changes | Not assessed separately between taxon-specific calibration and projection areas. Collinearity of the selected predictors was assessed across the common environmental domain (Tables S1.4–S1.5). |

| Reporting item | Location or specification |
| --- | --- |
| D8 — Prediction outside calibration conditions | The fitted models were projected across all complete environmental pixels in the buffered domain using S4DM projection functions. No additional clamping or novelty mask was specified in run.R; algorithm-specific default extrapolation behaviour was not separately audited. |
| D9 — Projection inputs | The same seven environmental layers and standardisation parameters as in calibration (B1 and C7). No alternative climate scenario or future time slice was used. |
| D10 — Projection product versions | Identical source products and raster files to those used for calibration (B2). No additional downloads for projection. |
| D11 — Projection grain | 30 arcseconds; predictions subsequently aggregated to 0.25° cells for floristic regionalisation (Appendix S2). |
| D12 — Projection time frame | The same source reference periods as calibration (B4); no temporal transfer was undertaken. |

**Table S1.2. Environmental variables considered for the species distribution models. The modelling set included seven predictors.**

| Source | Candidate variables | Retained predictors |
| --- | --- | --- |
| CHELSA v2.1 | BIO1–BIO19 and mean annual vapour pressure deficit | BIO2, BIO4, BIO15 and BIO19 |
| Wilson & Jetz (2016) | Mean annual cloud frequency and intra-annual cloud-frequency seasonality | Mean annual cloud frequency (CLD) |
| Global Aridity Index v3.1 (Zomer et al., 2022) | Aridity index | Aridity index (ARI) |
| Copernicus DEM GLO-30 | Elevation | Elevation (ELV) |

BIO2, mean diurnal temperature range. BIO4, temperature seasonality. BIO15, precipitation seasonality. BIO19, mean monthly precipitation of the coldest quarter. ARI is dimensionless and reported on the source raster scale (precipitation divided by reference evapotranspiration, multiplied by 10,000). Higher ARI indicates wetter conditions. ELV denotes elevation and CLD denotes mean annual cloud frequency.

**Table S1.3. Taxon-level modelling audit with sample sizes, model outcomes and training diagnostics. See Supporting_Information_Tables.xlsx.**

**Table S1.4. Pairwise Spearman correlations among the seven retained predictors across complete pixels in the environmental calibration domain. See Supporting_Information_Tables.xlsx. Table S1.5 reports diagnostics from the separate 10,000-cell sample.**

We assessed multicollinearity among the seven retained predictors using the centres of 10,000 grid cells sampled without replacement from the 30-arcsecond grid. We sampled cells with complete predictor coverage within the Caatinga Domain and its 25-km buffer (random seed 42). We reconstructed the buffer from the study-area boundary in SIRGAS 2000 / Brazil Polyconic (EPSG:5880). Variance inflation factors (VIFs) ranged from 1.39 to 3.49. The largest absolute Spearman correlation in the sample was 0.563 (BIO4 and BIO15). This assessment was performed on the predictor set used for model fitting.

**Table S1.5. Variance inflation factors and the strongest pairwise Spearman correlation for each retained environmental predictor. See Supporting_Information_Tables.xlsx.**

### Appendix S2 Bioregion delineation and spatial refinement

The 0.25° grid comprised 1,297 cells intersecting the Caatinga Domain. Of these, 1,257 had at least one taxon in the main integrated matrix and entered the Hellinger transformation and k-means clustering. The remaining 40 cells were unclassified in the floristic partition. We rasterised the full 0.25° cell polygons on the 30-arcsecond modelling grid, assigning each pixel to the cell containing its centre. Each confirmed record inherited the cell ID of the pixel containing its coordinates. In the main scenario, modelled presence required at least one pixel within the Caatinga Domain classified as present by all three algorithms and assigned to that cell.

We used 50-fold cross-validation for the main partition. Cross-validation error was the mean squared Euclidean distance of held-out cells to their nearest training centroid in Hellinger space. The first relative error reduction below 5% occurred from $k = 2$ to $k = 3$, and the first below 3% from $k = 5$ to $k = 6$. The resulting candidate range was $k = 2–5$. Spatial coherence was summarised by the cluster-size-weighted mean of Moran’s I for binary membership in each group, using row-standardised queen contiguity weights. Spatial discontinuity was quantified by counting connected components separately for each cluster of the main partition at candidate values of $k$. Components were defined by queen adjacency on the original 0.25° grid, using cell centres to identify cells of the same cluster sharing an edge or a vertex before clipping to the domain boundary. We also recorded the number and percentage of cells in the largest component of each cluster and the number of single-cell components (Table S2.2).

**Table S2.1. Cross-validation and spatial diagnostics for the main k-means partition.**

| k | CV error | Decrease to k + 1 (%) | Weighted mean Moran’s I |
|---|---|---|---|
| 2 | 0.6006 | 4.22 | 0.555 |
| 3 | 0.5752 | 3.94 | 0.469 |
| 4 | 0.5526 | 3.10 | 0.581 |
| 5 | 0.5354 | 1.80 | 0.530 |
| 6 | 0.5258 | 3.33 | 0.499 |
| 7 | 0.5083 | 1.52 | 0.494 |
| 8 | 0.5006 | 0.50 | 0.500 |
| 9 | 0.4980 | 1.65 | 0.500 |
| 10 | 0.4898 | 1.87 | 0.492 |
| 11 | 0.4807 | 1.27 | 0.483 |
| 12 | 0.4746 | 1.08 | 0.495 |
| 13 | 0.4695 | — | 0.462 |

**Table S2.2. Spatially connected components within clusters of the main candidate bioregionalisations.**

| $k$ | Cluster | Grid cells | Components | Largest component, n (%) | Single-cell components |
|:---:|:---:|---:|---:|---:|---:|
| 2 | 1 | 525 | 14 | 439 (83.6%) | 5 |
| 2 | 2 | 732 | 6 | 614 (83.9%) | 1 |
| 3 | B1 | 412 | 22 | 243 (59.0%) | 9 |
| 3 | B2 | 368 | 19 | 110 (29.9%) | 8 |
| 3 | B3 | 477 | 25 | 181 (37.9%) | 10 |
| 4 | 1 | 421 | 19 | 263 (62.5%) | 5 |
| 4 | 2 | 225 | 11 | 118 (52.4%) | 3 |
| 4 | 3 | 371 | 14 | 248 (66.8%) | 9 |
| 4 | 4 | 240 | 23 | 86 (35.8%) | 11 |
| 5 | 1 | 227 | 12 | 121 (53.3%) | 4 |
| 5 | 2 | 269 | 21 | 179 (66.5%) | 6 |
| 5 | 3 | 226 | 13 | 151 (66.8%) | 5 |
| 5 | 4 | 252 | 30 | 88 (34.9%) | 16 |
| 5 | 5 | 283 | 21 | 83 (29.3%) | 7 |

Cluster labels are specific to each partition. The largest-component percentage is relative to the number of cells in that cluster. Total numbers of components for $k = 2, 3, 4$ and $5$ were 20, 66, 67 and 97, respectively.

Across the candidate partitions ($k = 2–5$), agreement with the main partition was high when only the 465 modelled taxa were retained and lower under relaxed voting thresholds (Table 1; Table S2.3). Agreement with the Simpson turnover dissimilarity and UPGMA partitions is also reported in Table S2.3.

**Table S2.3. Diagnostics and cell-level partition agreement across all tested values of k. See Supporting_Information_Tables.xlsx.**

### Sensitivity of the regionalisation at k 2

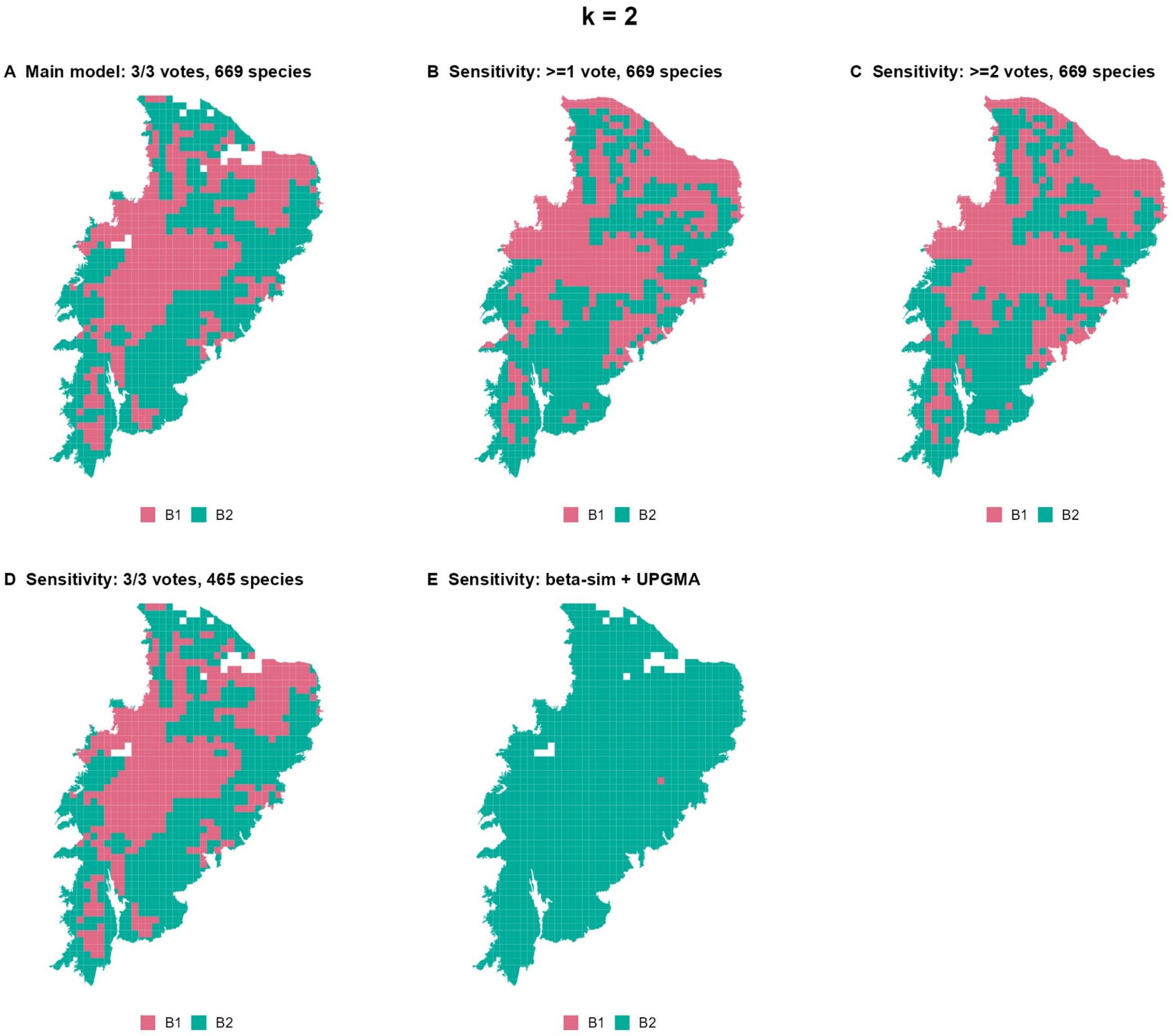



**Figure S2.1. Bryophyte regionalisations at $k = 2$ across modelling and clustering scenarios. (a) Main partition, 669 taxa and unanimous voting. (b) At least one vote, 669 taxa. (c) At least two votes, 669 taxa. (d) Unanimous voting, 465 taxa with valid models. (e) Simpson turnover dissimilarity and UPGMA applied to the main integrated matrix. Panels (a–d) use k-means after Hellinger transformation. Colours in the alternative partitions were matched to the main partition at the same k by spatial overlap. White cells are unclassified.**

#### Sensitivity of the regionalisation at k 3

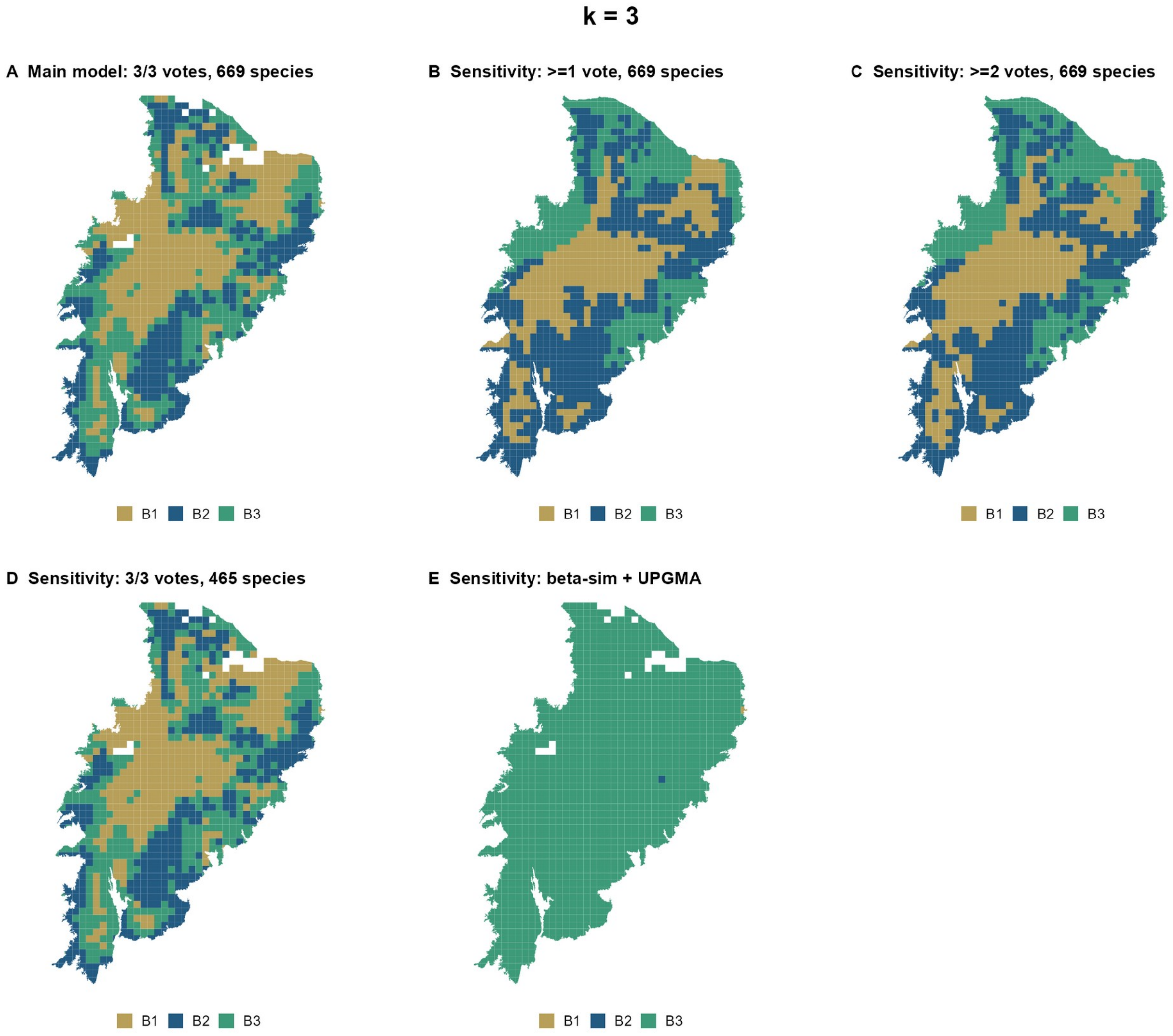


**Figure S2.2. Bryophyte regionalisations at $k = 3$ across modelling and clustering scenarios. (a) Main partition, 669 taxa and unanimous voting. (b) At least one vote, 669 taxa. (c) At least two votes, 669 taxa. (d) Unanimous voting, 465 taxa with valid models. (e) Simpson turnover dissimilarity and UPGMA applied to the main integrated matrix. Panels (a–d) use k-means after Hellinger transformation. Colours in the alternative partitions were matched to the main partition at the same k by spatial overlap. White cells are unclassified.**

At this value of k, the UPGMA partition placed 1,255 of 1,257 classified cells in a single group.

#### Sensitivity of the regionalisation at k 4

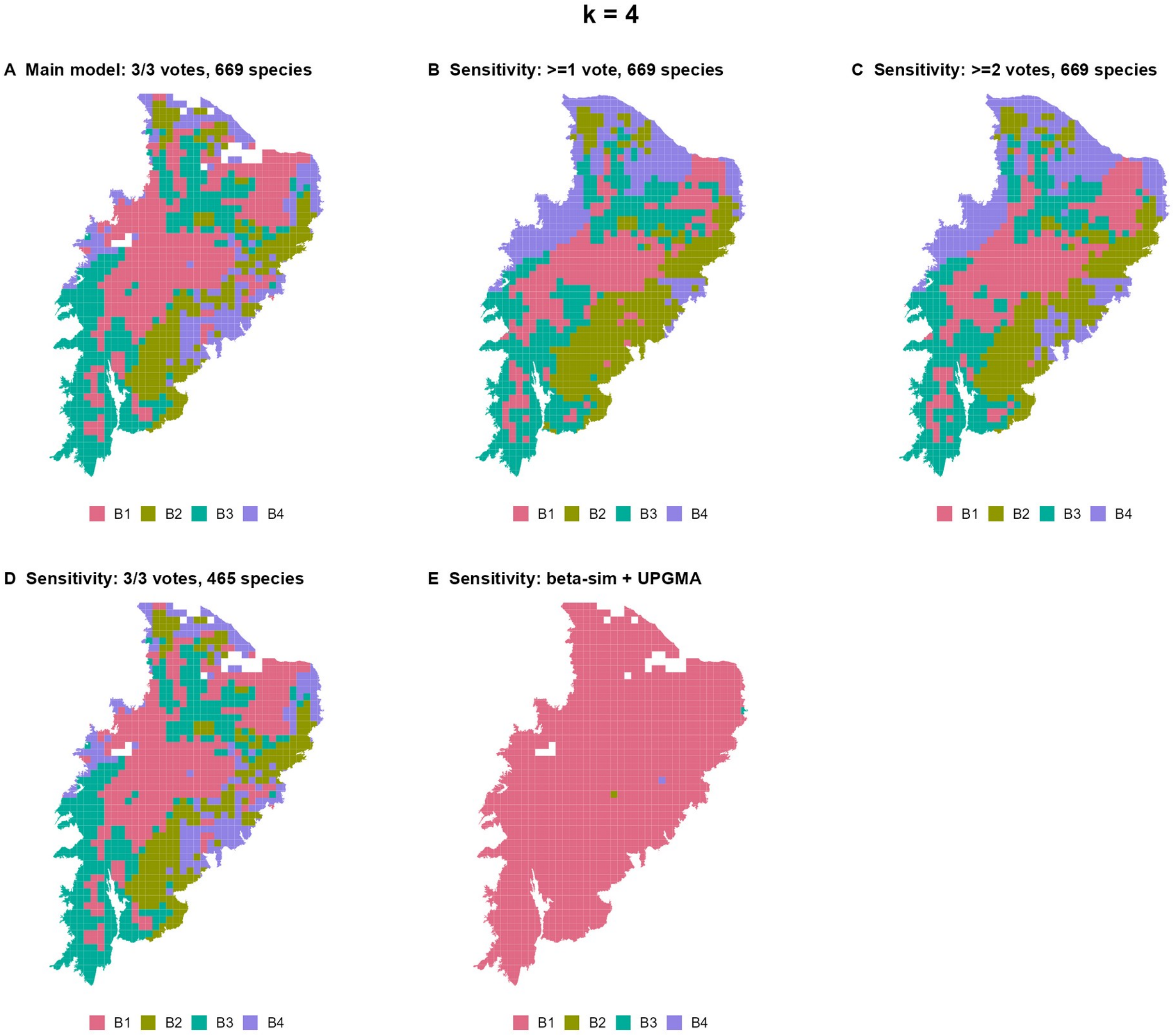


**Figure S2.3. Bryophyte regionalisations at $k = 4$ across modelling and clustering scenarios. (a) Main partition, 669 taxa and unanimous voting. (b) At least one vote, 669 taxa. (c) At least two votes, 669 taxa. (d) Unanimous voting, 465 taxa with valid models. (e) Simpson turnover dissimilarity and UPGMA applied to the main integrated matrix. Panels (a–d) use k-means after Hellinger transformation. Colours in the alternative partitions were matched to the main partition at the same k by spatial overlap. White cells are unclassified.**

#### Sensitivity of the regionalisation at k 5

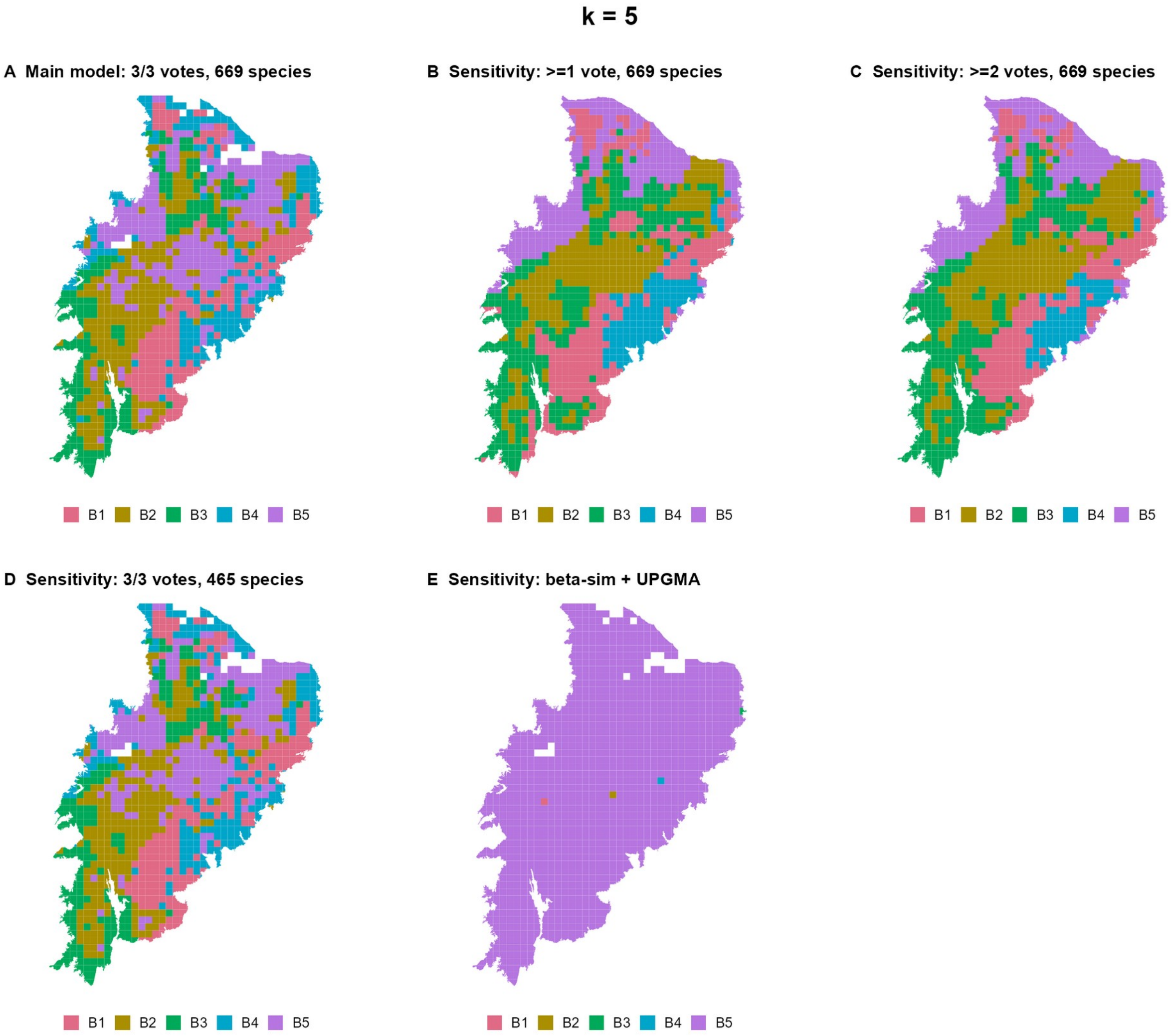


**Figure S2.4. Bryophyte regionalisations at $k = 5$ across modelling and clustering scenarios. (a) Main partition, 669 taxa and unanimous voting. (b) At least one vote, 669 taxa. (c) At least two votes, 669 taxa. (d) Unanimous voting, 465 taxa with valid models. (e) Simpson turnover dissimilarity and UPGMA applied to the main integrated matrix. Panels (a–d) use k-means after Hellinger transformation. Colours in the alternative partitions were matched to the main partition at the same k by spatial overlap. White cells are unclassified.**

### Sensitivity of the regionalisation at k 6

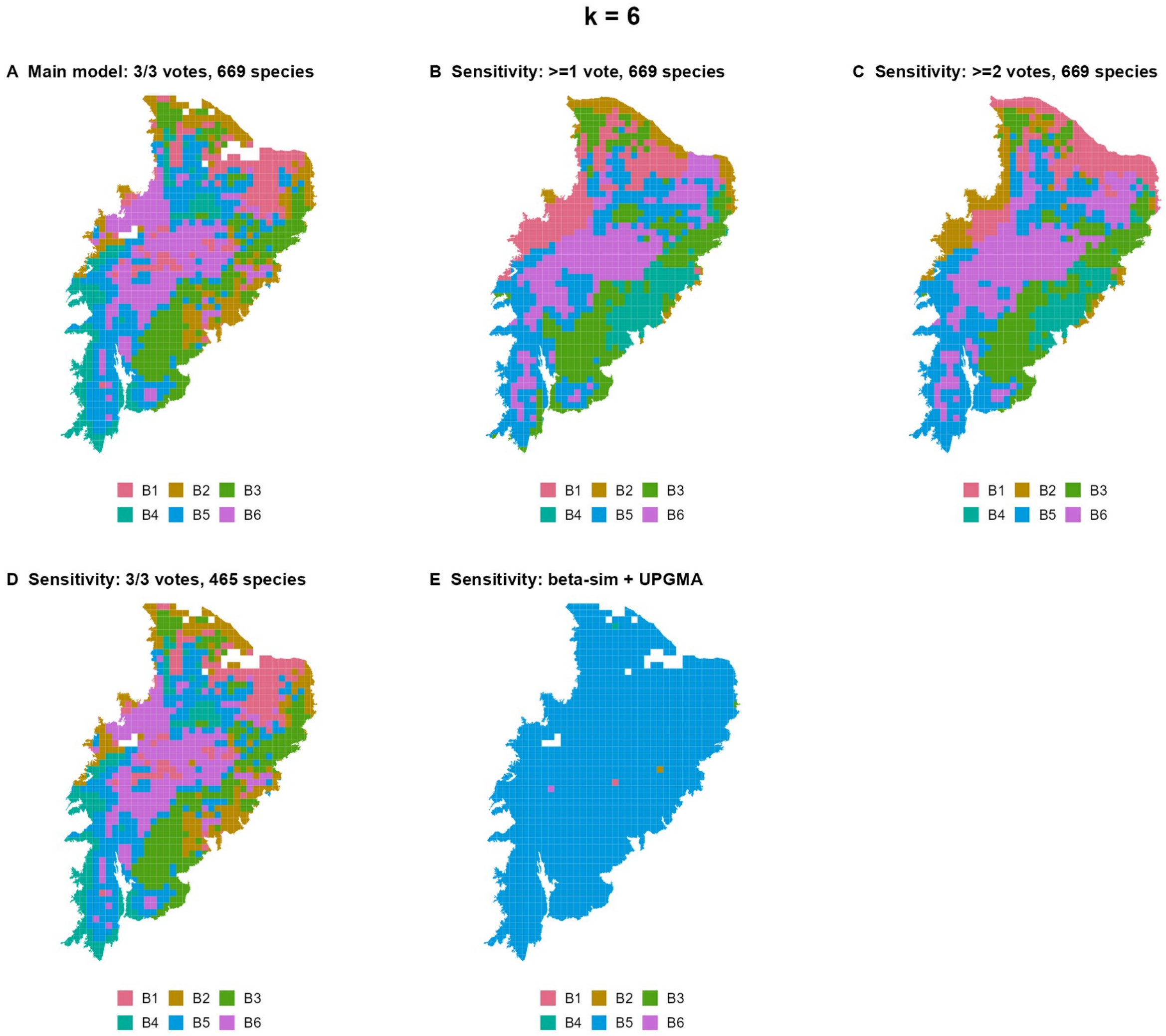


**Figure S2.5. Bryophyte regionalisations at $k = 6$ across modelling and clustering scenarios. (a) Main partition, 669 taxa and unanimous voting. (b) At least one vote, 669 taxa. (c) At least two votes, 669 taxa. (d) Unanimous voting, 465 taxa with valid models. (e) Simpson turnover dissimilarity and UPGMA applied to the main integrated matrix. Panels (a–d) use k-means after Hellinger transformation. Colours in the alternative partitions were matched to the main partition at the same k by spatial overlap. White cells are unclassified.**

### Sensitivity of the regionalisation at k 7

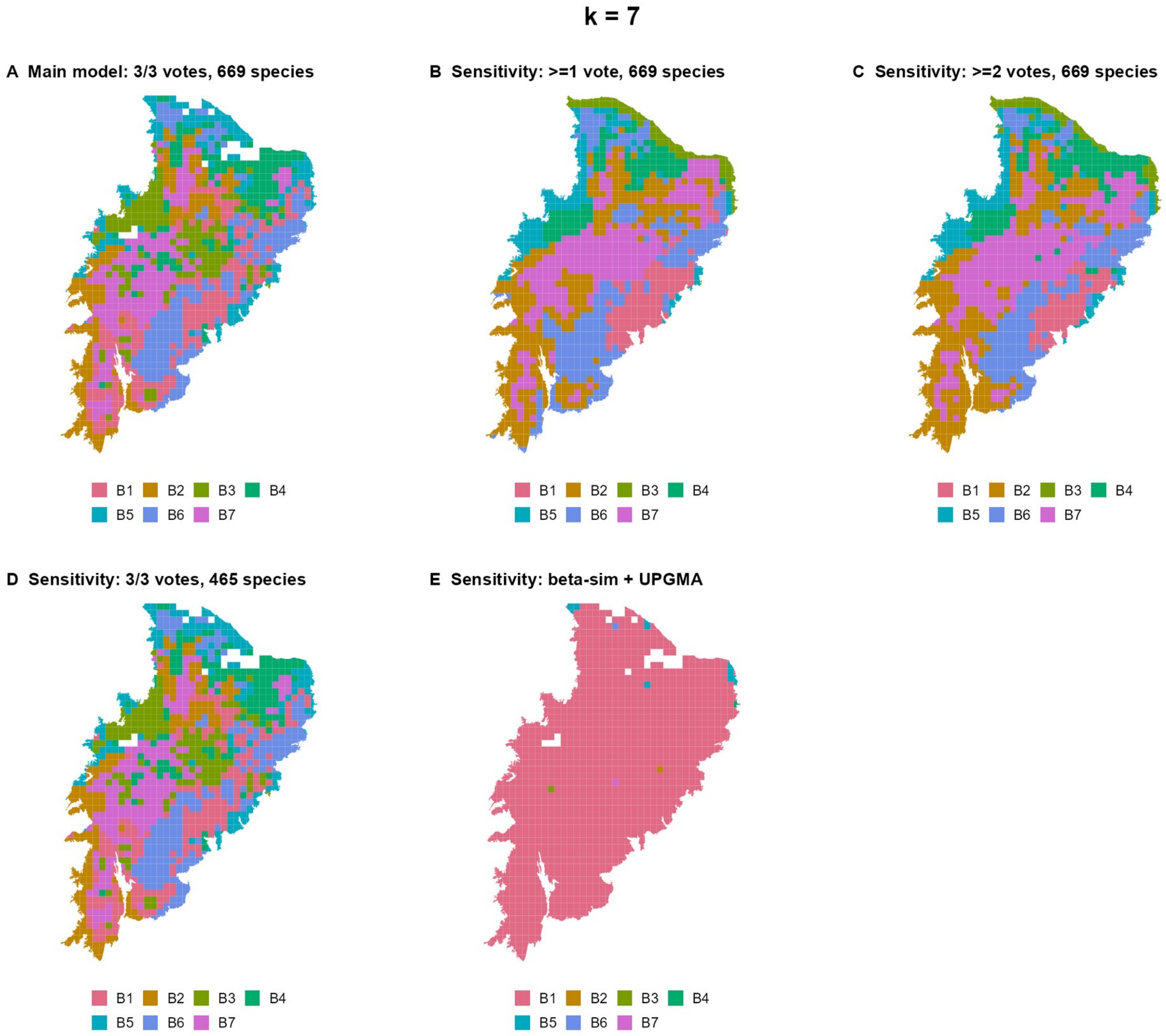


**Figure S2.6. Bryophyte regionalisations at $k = 7$ across modelling and clustering scenarios. (a) Main partition, 669 taxa and unanimous voting. (b) At least one vote, 669 taxa. (c) At least two votes, 669 taxa. (d) Unanimous voting, 465 taxa with valid models. (e) Simpson turnover dissimilarity and UPGMA applied to the main integrated matrix. Panels (a–d) use k-means after Hellinger transformation. Colours in the alternative partitions were matched to the main partition at the same k by spatial overlap. White cells are unclassified.**

### Sensitivity of the regionalisation at k 8

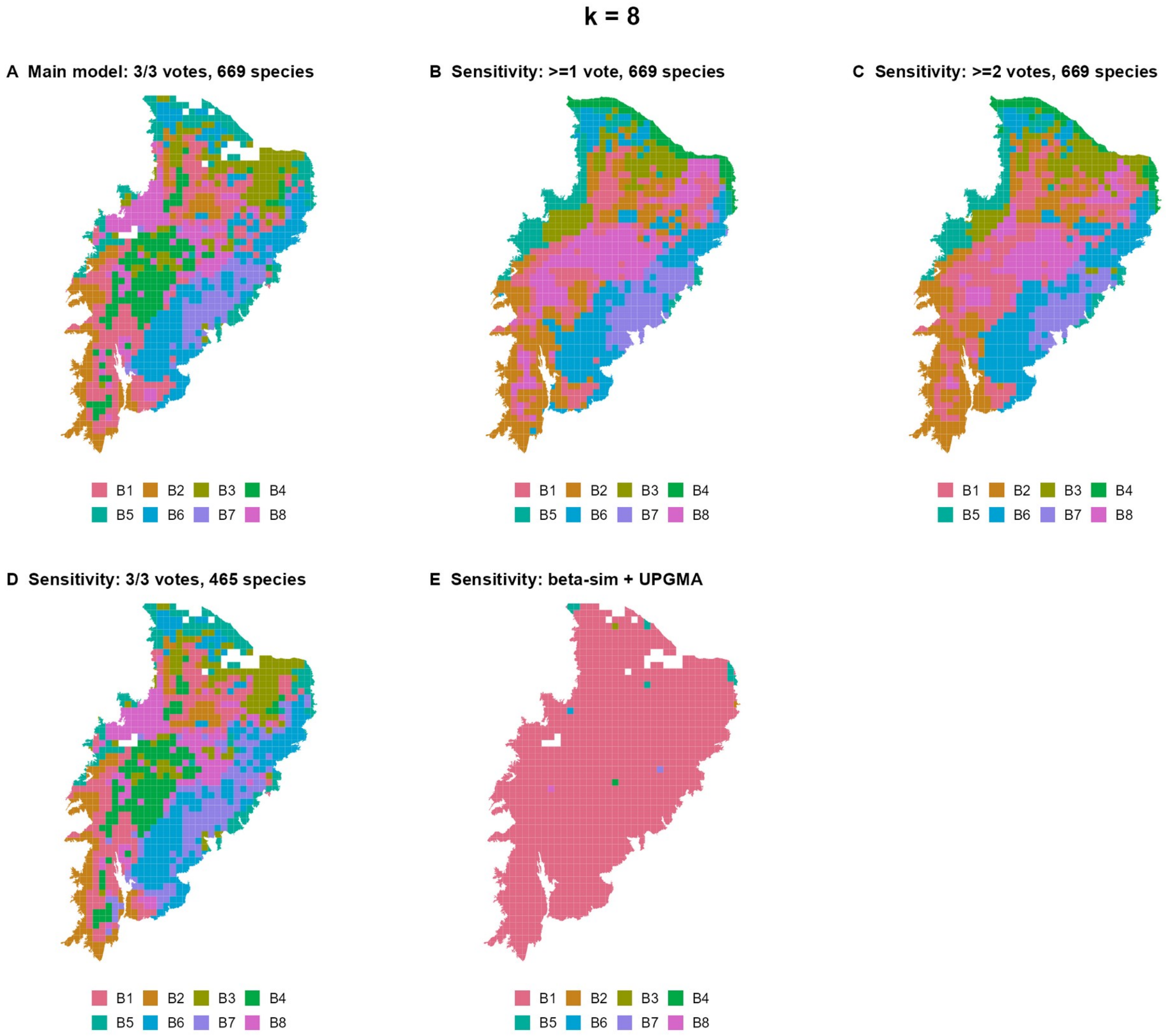


**Figure S2.7. Bryophyte regionalisations at $k = 8$ across modelling and clustering scenarios. (a) Main partition, 669 taxa and unanimous voting. (b) At least one vote, 669 taxa. (c) At least two votes, 669 taxa. (d) Unanimous voting, 465 taxa with valid models. (e) Simpson turnover dissimilarity and UPGMA applied to the main integrated matrix. Panels (a–d) use k-means after Hellinger transformation. Colours in the alternative partitions were matched to the main partition at the same k by spatial overlap. White cells are unclassified.**

### Sensitivity of the regionalisation at k 9

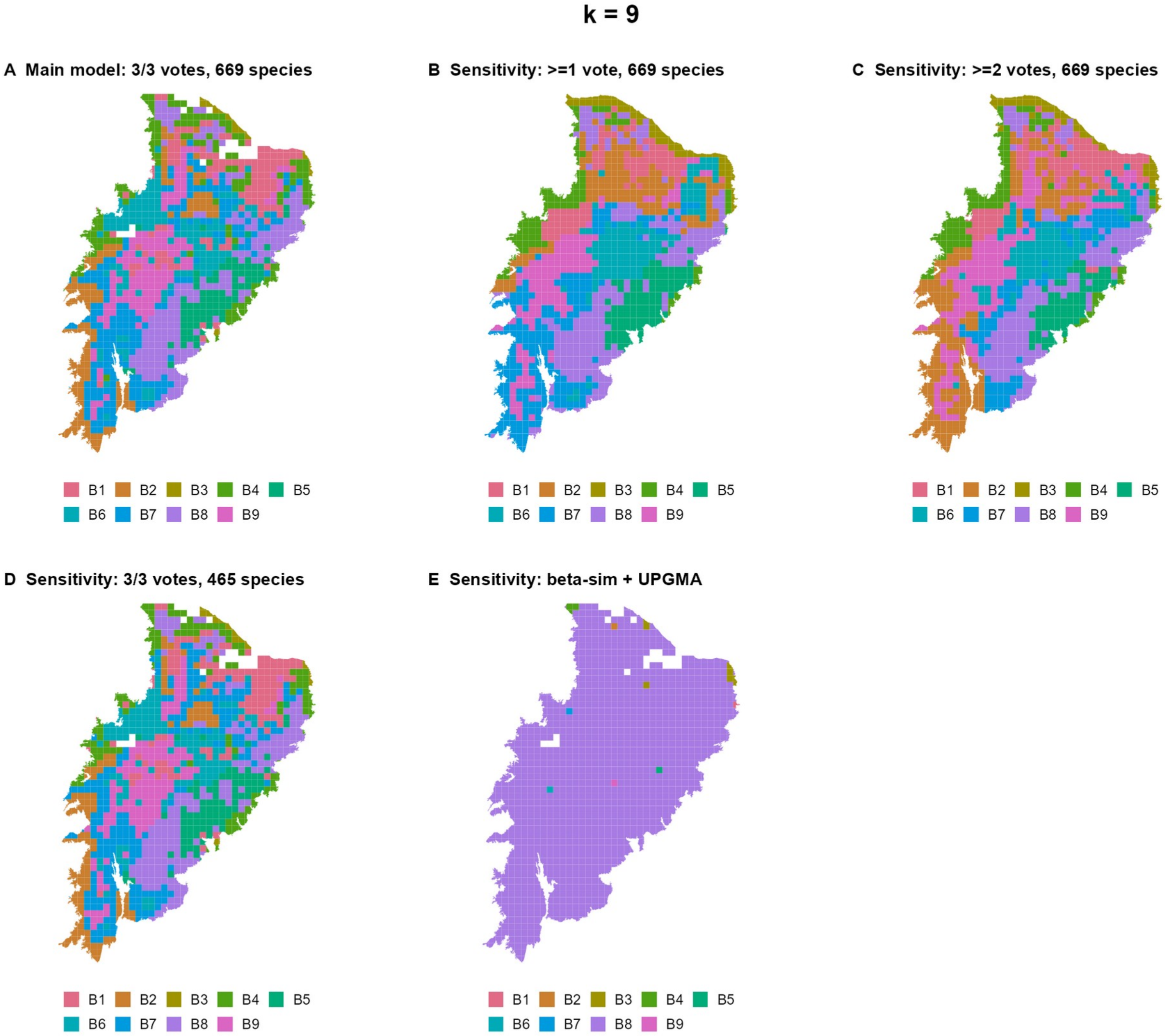


**Figure S2.8. Bryophyte regionalisations at $k = 9$ across modelling and clustering scenarios. (a) Main partition, 669 taxa and unanimous voting. (b) At least one vote, 669 taxa. (c) At least two votes, 669 taxa. (d) Unanimous voting, 465 taxa with valid models. (e) Simpson turnover dissimilarity and UPGMA applied to the main integrated matrix. Panels (a–d) use k-means after Hellinger transformation. Colours in the alternative partitions were matched to the main partition at the same k by spatial overlap. White cells are unclassified.**

### Sensitivity of the regionalisation at k 10

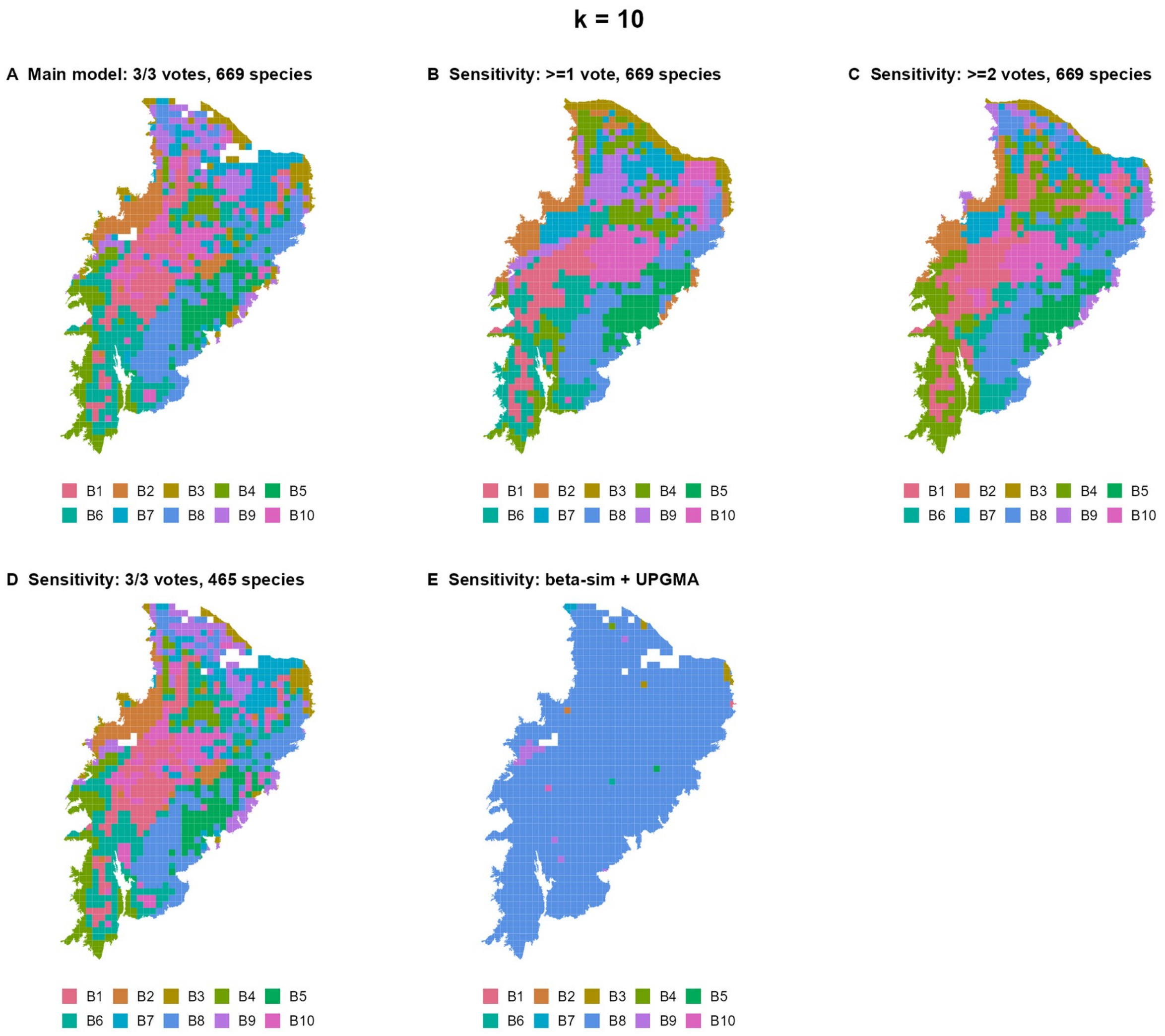



**Figure S2.9. Bryophyte regionalisations at k = 10 across modelling and clustering scenarios. (a) Main partition, 669 taxa and unanimous voting. (b) At least one vote, 669 taxa. (c) At least two votes, 669 taxa. (d) Unanimous voting, 465 taxa with valid models. (e) Simpson turnover dissimilarity and UPGMA applied to the main integrated matrix. Panels (a–d) use k-means after Hellinger transformation. Colours in the alternative partitions were matched to the main partition at the same k by spatial overlap. White cells are unclassified.**

### Sensitivity of the regionalisation at k 11

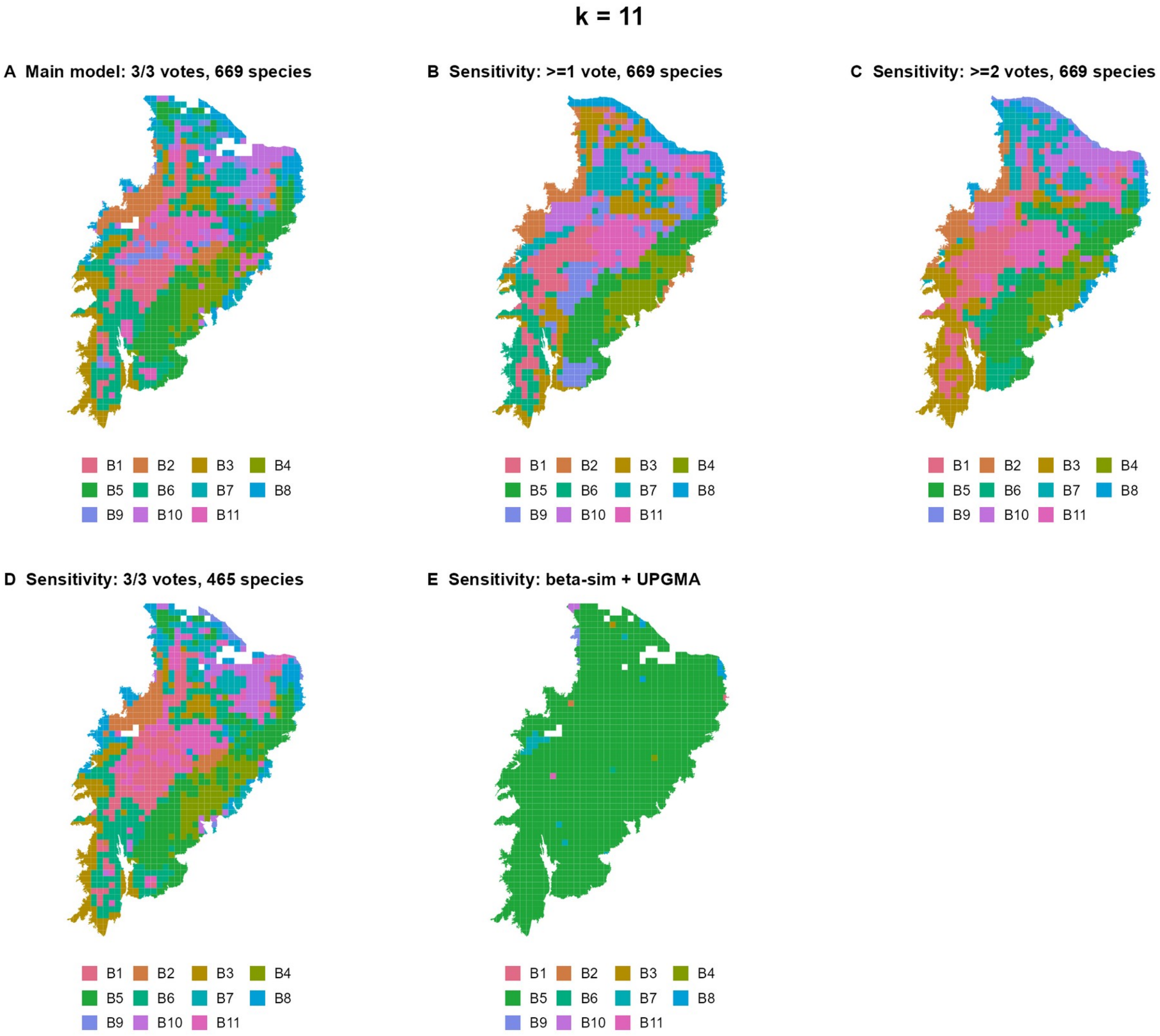


**Figure S2.10. Bryophyte regionalisations at $k = 11$ across modelling and clustering scenarios. (a) Main partition, 669 taxa and unanimous voting. (b) At least one vote, 669 taxa. (c) At least two votes, 669 taxa. (d) Unanimous voting, 465 taxa with valid models. (e) Simpson turnover dissimilarity and UPGMA applied to the main integrated matrix. Panels (a–d) use k-means after Hellinger transformation. Colours in the alternative partitions were matched to the main partition at the same k by spatial overlap. White cells are unclassified.**

### Sensitivity of the regionalisation at k 12

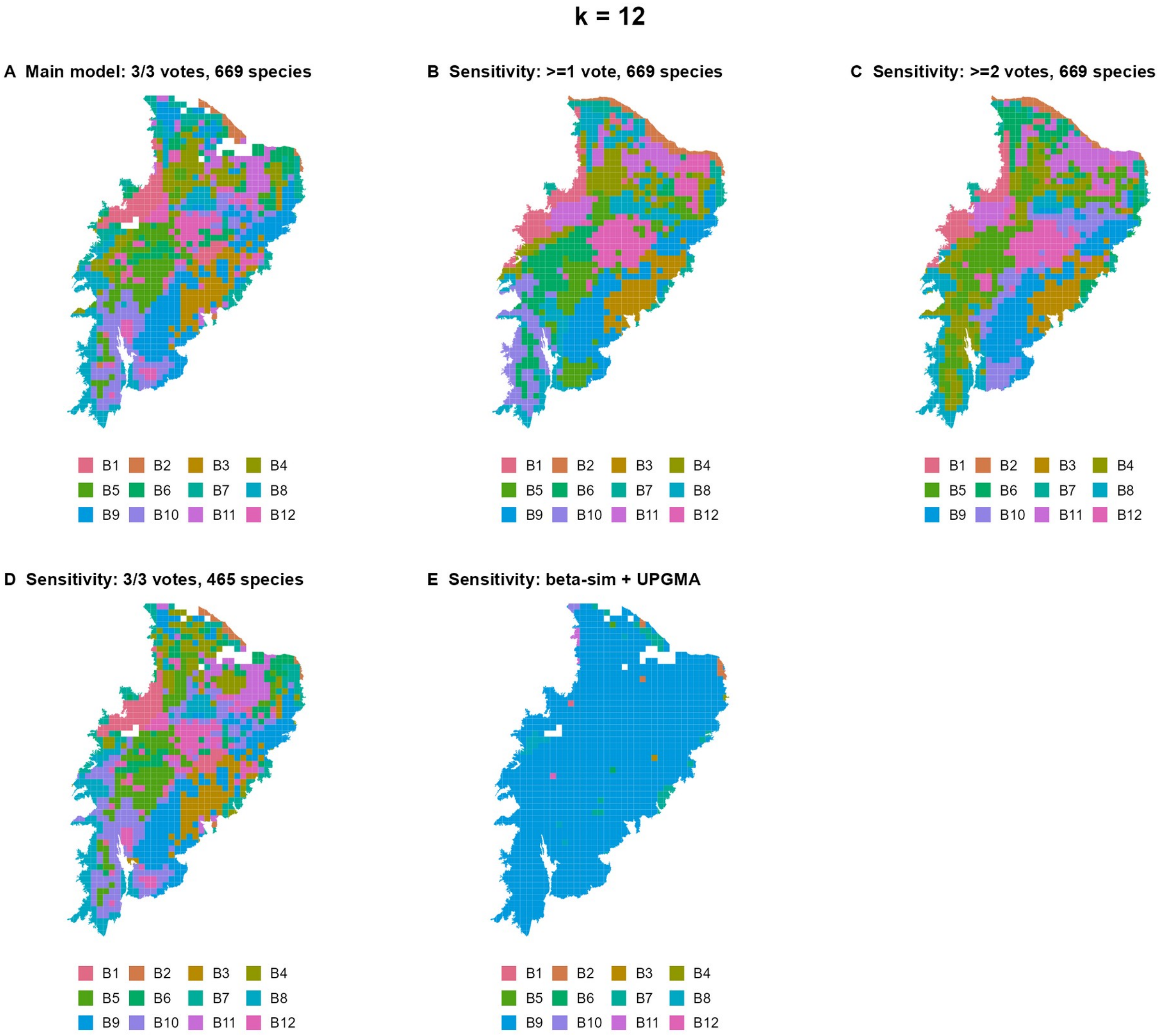


**Figure S2.11. Bryophyte regionalisations at $k = 12$ across modelling and clustering scenarios. (a) Main partition, 669 taxa and unanimous voting. (b) At least one vote, 669 taxa. (c) At least two votes, 669 taxa. (d) Unanimous voting, 465 taxa with valid models. (e) Simpson turnover dissimilarity and UPGMA applied to the main integrated matrix. Panels (a–d) use k-means after Hellinger transformation. Colours in the alternative partitions were matched to the main partition at the same k by spatial overlap. White cells are unclassified.**

#### Sensitivity of the regionalisation at k 13

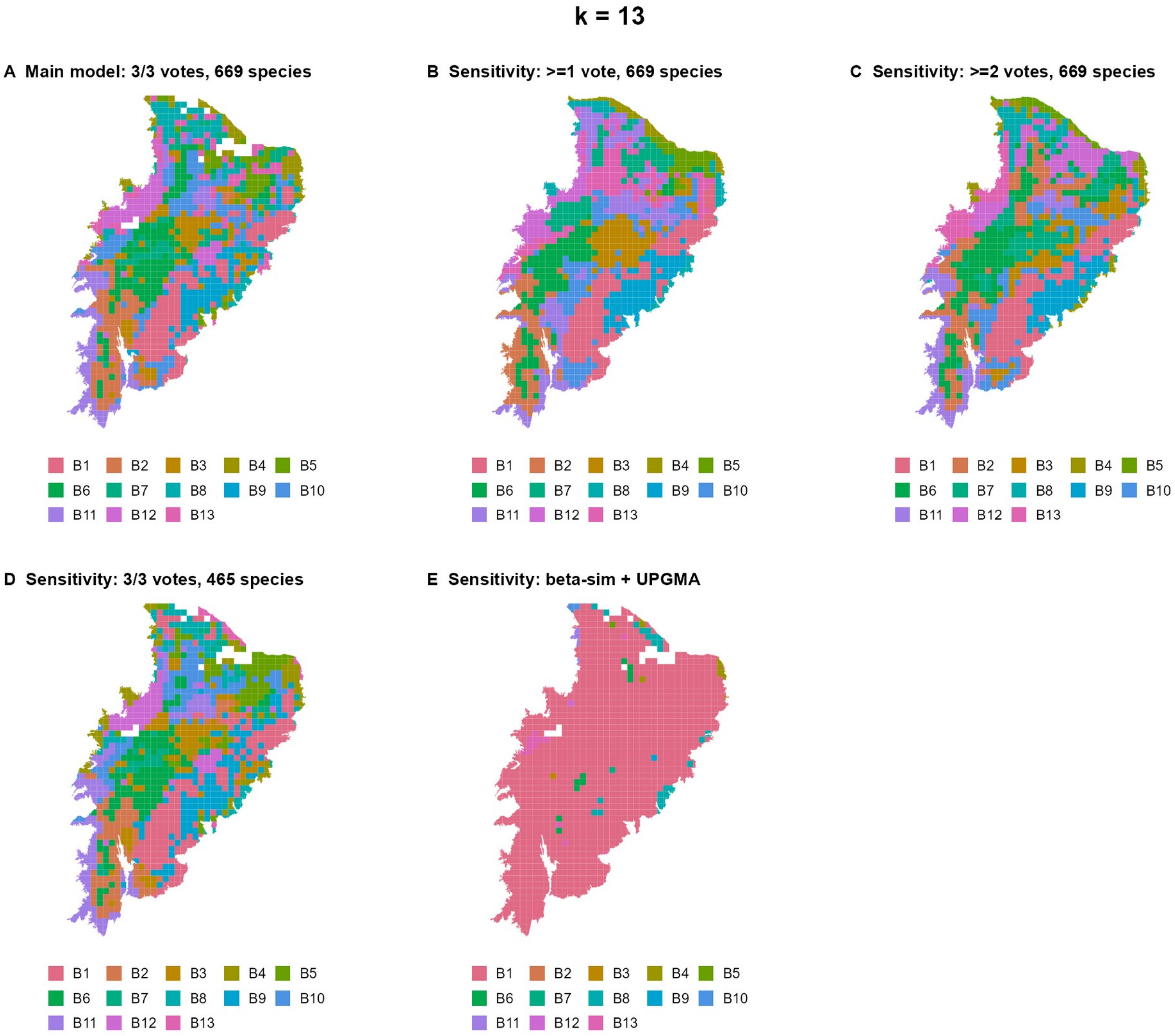



**Figure S2.12. Bryophyte regionalisations at $k = 13$ across modelling and clustering scenarios. (a) Main partition, 669 taxa and unanimous voting. (b) At least one vote, 669 taxa. (c) At least two votes, 669 taxa. (d) Unanimous voting, 465 taxa with valid models. (e) Simpson turnover dissimilarity and UPGMA applied to the main integrated matrix. Panels (a–d) use k-means after Hellinger transformation. Colours in the alternative partitions were matched to the main partition at the same k by spatial overlap. White cells are unclassified.**

#### Random Forest refinement and classification support

**Table S2.4. Random Forest diagnostics for the three parent bioregions. Environmental means of classified cells at 0.25° were used for model training. Class probabilities were projected onto 30-arcsecond pixels.**

| Diagnostic | Value |
| --- | --- |
| Training cells | 1,257 |
| Environmental predictors | 7 |
| Trees | 1,000 |
| Predictors considered at each split | 3 |
| Minimum node size | 5 |
| Out-of-bag accuracy | 79.4% |
| Pixels classified | 1,032,313 |
| Median maximum class probability (Q25–Q75) | 0.768 (0.606–0.907) |

**Table S2.5. Out-of-bag confusion matrix and permutation importance of the environmental predictors for the three parent bioregions. See Supporting_Information_Tables.xlsx.**

### Appendix S3 Floristic differentiation and genus position along the aridity gradient

#### Indicator taxa

Indicator value (IndVal) was calculated on the integrated matrix at $k = 3$ for associations with individual bioregions. Specificity (A) measures how strongly a taxon is associated with a bioregion, and fidelity (B) is the proportion of cells in that bioregion where the taxon occurred in the integrated matrix. The workbook gives both IndVal (A × B) and its square root, the test statistic returned by multipatt. Permutation p-values are based on 999 permutations and adjusted by the Benjamini–Hochberg procedure.

**Table S3.1. Taxon-level IndVal results for the three main bioregions, including significant and non-significant associations. See Supporting_Information_Tables.xlsx.**

Significant associations by bioregion after Benjamini–Hochberg adjustment at $p < 0.05$ were B1, 2 taxa; B2, 318 taxa; and B3, 2 taxa.

#### Floristic differentiation using observed occurrences

For the occurrence-only analysis, we intersected the original record coordinates directly with the 0.25° vector grid clipped to the Caatinga Domain and retained records in cells with bioregion assignments. The two assignment rules can allocate records near cell boundaries to adjacent cells, so the observed cell incidences in this analysis can differ from those used to build the integrated matrix. Of 14,608 valid occurrence rows, 225 fell outside the clipped grid. The final analysis used 253 sampled cells and 663 recorded taxa. B1, B2 and B3 contributed 57, 119 and 77 cells, respectively, and 379, 13,014 and 990 records contributed to the sampling-effort covariate. The model used binomial responses and log(1 + number of records per cell) as the effort covariate. Multivariate significance was assessed by likelihood-ratio tests with 999 PIT-trap resamples.

**Table S3.2. Global and pairwise tests of floristic differentiation among bryophyte bioregions using observed occurrences.**

| Effect or comparison | Cells | Taxa | LR | p | BH-adjusted p |
| --- | --- | --- | --- | --- | --- |
| Sampling effort | 253 | 663 | 8,269.19 | 0.001 | — |
| Bioregion after sampling effort | 253 | 663 | 1,244.13 | 0.001 | — |
| B1 × B2 | 176 | 645 | 615.87 | 0.001 | 0.0015 |
| B1 × B3 | 134 | 224 | 405.20 | 0.001 | 0.0015 |
| B2 × B3 | 196 | 656 | 642.59 | 0.002 | 0.0020 |

LR, likelihood-ratio statistic. BH, Benjamini–Hochberg correction across the three pairwise tests. Pairwise models controlled for sampling effort and retained taxa with variable presence within the cells being compared.

**Table S3.3. Taxon-level likelihood-ratio statistics, step-down adjusted p-values and observed prevalence in each bioregion for all three pairwise comparisons. See Supporting_Information_Tables.xlsx.**

#### Genus position and breadth along the aridity gradient

We described each genus present in at least 10 integrated grid cells by the median aridity index (ARI) of occupied cells and its interquartile range (IQR). The 25th and 75th percentiles of genus-level ARI IQR were 1,282.25 and 1,668.02, respectively. Genera with IQR at or below the 25th percentile were classified as specialist-like, those at or above the 75th percentile as generalist-like, and those between the thresholds as intermediate. These classes describe relative aridity breadth within the study domain.

**Table S3.4. Median ARI, quartiles, IQR and relative breadth class for the 121 bryophyte genera included in the analysis. See Supporting_Information_Tables.xlsx.**

**Table S3.5. Floristic richness, taxa restricted to each bioregion and indicator taxa across the three bryophyte bioregions.**

| Metric | B1 | B2 | B3 |
| --- | ---: | ---: | ---: |
| Grid cells | 412 | 368 | 477 |
| Total taxon richness | 127 | 644 | 244 |
| Median richness per grid cell | 6 | 54 | 18 |
| Taxa restricted to the bioregion | 8 | 410 | 17 |
| Median observed richness per sampled cell | 2 | 9 | 2 |
| Significant indicator taxa | 2 | 318 | 2 |

Metrics are based on the integrated matrix at $k = 3$, except median observed richness, which uses only the sampled cells in the occurrence-only matrix (57 in B1, 119 in B2 and 77 in B3). A taxon was considered restricted to a bioregion if it occurred only in that bioregion in the integrated matrix. Indicator counts use Benjamini–Hochberg-adjusted $p < 0.05$.

**Table S3.6. Examples of genus-level position and breadth along the aridity gradient.**

| Genus | Occupied cells | Median ARI | ARI IQR | Breadth class |
| --- | ---: | ---: | ---: | --- |
| *Cyathodium* | 20 | 4,953.09 | 766.87 | Specialist-like |
| *Hyophiladelphus* | 44 | 5,144.56 | 1,196.18 | Specialist-like |
| *Lepidozia* | 11 | 7,239.26 | 542.13 | Specialist-like |
| *Micropterygium* | 40 | 6,956.73 | 995.92 | Specialist-like |
| *Notothylas* | 168 | 5,389.26 | 2,621.16 | Generalist-like |
| *Anthoceros* | 11 | 7,549.11 | 3,111.65 | Generalist-like |

Values and breadth classes are from Table S3.4. ARI is the aridity index on the source raster scale. Lower median ARI indicates more xeric regional conditions. The interquartile range (IQR) is Q75 minus Q25 across occupied cells.

#### Residual spatial autocorrelation and sensitivity analysis

We assessed residual spatial structure in the occurrence-only binomial manyglm with bioregion and log-transformed sampling effort as predictors. We calculated a multivariate Moran statistic from cross-products of centred Dunn–Smyth residuals for neighbouring cells. Neighbours were defined using four distance bands between grid-cell centres (0–40, >40–80, >80–160 and >160–320 km) and a symmetrised graph of each cell’s four nearest neighbours. For each neighbourhood, we permuted whole multivariate residual vectors across cells 999 times and calculated one-sided p-values for positive autocorrelation. We repeated the diagnostic for five residual draws and for two taxon sets. We applied Holm adjustment across the five neighbourhoods within each draw and taxon set. The diagnostic and sensitivity analysis were run in R 4.6.1 using the observed-spatial mode of run.R in Caatinga_Bryophyte_Reproducibility_v7.zip.

**Table S3.7. Multivariate residual spatial autocorrelation in the occurrence-only manyglm.**

| Neighbourhood | Cell pairs | Cells with neighbours | Median Moran’s I (663 taxa) | Adjusted p range (663 taxa) | Median Moran’s I (102 taxa) | Adjusted p range (102 taxa) |
| --- | --- | --- | --- | --- | --- | --- |
| 0–40 km | 333 | 225 | 0.0019 | 0.005–0.064 | 0.0142 | 0.005–0.010 |
| >40–80 km | 495 | 231 | -0.0016 | 0.020–0.952 | 0.0025 | 0.018–0.688 |
| >80–160 km | 2015 | 253 | -0.0035 | 0.048–1.000 | -0.0002 | 0.005–0.562 |
| >160–320 km | 6015 | 253 | -0.0042 | 0.390–1.000 | -0.0029 | 0.018–0.688 |
| Four nearest neighbours | 628 | 253 | -0.0008 | 0.020–0.952 | 0.0055 | 0.006–0.040 |

The second taxon set included taxa recorded in at least ten cells. Values summarise the five residual draws. At 0–40 km, adjusted p was below 0.05 in four draws for all taxa and in all five draws for the more frequently recorded taxa. For that subset, adjusted p was also below 0.05 in all five draws under the four-nearest-neighbour definition.

For the sensitivity analysis, we restricted the observed data to the sampling-effort range shared by all three bioregions (1–66 records per cell) and retained cells sequentially in a seeded random order, requiring separation of more than 40 km. The resulting subsample contained 108 cells (32 in B1, 42 in B2 and 34 in B3) and 243 variable taxa. The minimum separation was 54.1 km. The global effect of bioregion persisted in a likelihood-ratio comparison of models with and without bioregion, both adjusted for sampling effort ($LR = 558.72$, $p = 0.001$, 999 PIT-trap resamples). This comparison uses one spatially thinned subsample and evaluates only the global contrast. Residual spatial dependence and unequal sampling still warrant caution when interpreting pairwise and taxon-level tests. Reference outputs are archived in reference/S3/observed_spatial/, including moran_summary.csv and global_sensitivity.csv.

### Appendix S4 Environmental differentiation and floristic ordination

We summarised the seven environmental predictors for each bioregion using cell-level means and compared the distributions by their medians and quartiles. We report Moran’s I to document spatial autocorrelation in the predictors and present regional environmental contrasts descriptively.

**Table S4.1. Spatial autocorrelation of the seven environmental predictors and their associations with the three-dimensional floristic NMDS based on 1,257 cells.**

| Predictor | Moran’s I | Moran BH p | NMDS1 | NMDS2 | NMDS3 | envfit $R^2$ | envfit BH p |
| --- | --- | --- | --- | --- | --- | --- | --- |
| ELV | 0.834 | 0.002 | -0.249 | 0.966 | -0.065 | 0.470 | 0.001 |
| ARI | 0.812 | 0.002 | -0.785 | -0.547 | -0.292 | 0.434 | 0.001 |
| BIO2 | 0.845 | 0.002 | 0.474 | 0.826 | -0.305 | 0.362 | 0.001 |
| BIO19 | 0.928 | 0.002 | -0.167 | -0.985 | 0.039 | 0.323 | 0.001 |
| BIO15 | 0.975 | 0.002 | 0.408 | -0.014 | -0.913 | 0.298 | 0.001 |
| BIO4 | 0.963 | 0.002 | -0.045 | 0.603 | 0.797 | 0.214 | 0.001 |
| CLD | 0.868 | 0.002 | -0.376 | -0.411 | 0.831 | 0.160 | 0.001 |

Moran’s I and environmental vector fits used 999 permutations. BH, Benjamini–Hochberg correction within each analysis. NMDS1–NMDS3 are the direction cosines of the fitted vectors. Predictor names are given in Table S1.2.

**Table S4.2. Environmental distributions by bioregion and the regional median z-scores used in the main-text environmental profiles. See Supporting_Information_Tables.xlsx. The workbook retains the source scales used in the analyses. For display in Figure 4c, the archived ARI medians were divided by 10,000 and the BIO4 and CLD medians by 100. The z-scores are identical on both scales.**

The two-dimensional non-metric multidimensional scaling (NMDS) solution had stress = 0.224. The three-dimensional solution had stress = 0.168. The ordination used Euclidean distances on the Hellinger-transformed integrated presence–absence matrix. Figure S4.1 shows all three axis pairs.

#### Projections of the three-dimensional floristic ordination

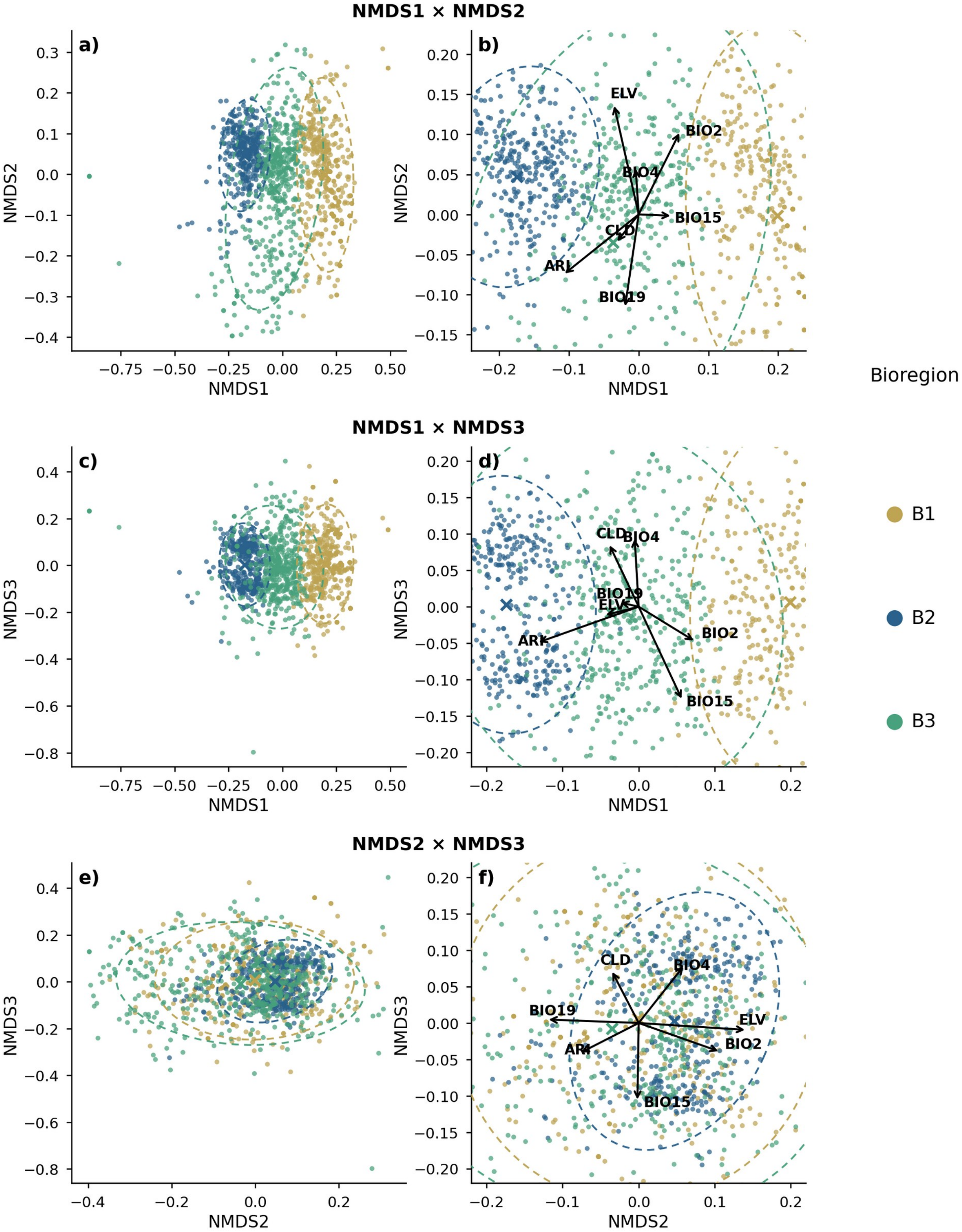



**Figure S4.1. Pairwise projections of the three-dimensional floristic NMDS for the Caatinga Domain (stress = 0.168). Panels (a, b) show NMDS1 and NMDS2, (c, d) show NMDS1 and NMDS3, and (e, f) show NMDS2 and NMDS3. Panels (a, c, e) show the full score ranges. Panels (b, d, f) show enlarged views with descriptive ellipses, bioregion centroids and the projected environmental vectors. All seven vectors were fitted to the full three-dimensional ordination. Their directions indicate increasing predictor values, and the $R^2$ values in Table S4.1 summarise the strength of their associations with the full ordination. The same predictors were used to model the distributions included in the floristic matrix.**

**Table S4.3. Proportional area (%) of vegetation classes within the bryophyte bioregions and subregions of the Caatinga Domain, based on the IBGE (2026) vegetation classification.**

| Vegetation class | B1 | B2 | B3 | B2.1 | B2.2 | B2.3 | B2.4 | B2.5 |
| --- | --- | --- | --- | --- | --- | --- | --- | --- |
| Xerophytic Caatinga vegetation<br>(Savana-Estépica) | 85.23 | 37.84 | 56.89 | 17.57 | 12.68 | 66.83 | 57.24 | 51.83 |
| Vegetation contact zones<br>(Contato (Ecótono e Encrave)) | 9.01 | 33.49 | 29.04 | 39.47 | 36.02 | 29.21 | 27.87 | 32.13 |
| Seasonal deciduous forest<br>(Floresta Estacional Decidual) | 1.30 | 16.27 | 9.24 | 11.76 | 42.13 | 1.13 | 5.37 | 7.91 |
| Seasonal semideciduous forest<br>(Floresta Estacional Semidecidual) | 1.10 | 5.50 | 1.27 | 10.68 | 5.64 | 0.43 | 1.21 | 6.99 |
| Savanna<br>(Savana) | 0.18 | 2.95 | 1.15 | 10.00 | 2.80 | 1.01 | 0.02 | 0.47 |
| Vegetation refuge<br>(Refúgio Vegetacional) | 0.11 | 2.01 | 0.10 | 9.34 | 0.09 | 1.11 | — | 0.01 |
| Open ombrophilous forest<br>(Floresta Ombrófila Aberta) | <0.01 | 1.14 | 0.03 | — | 0.24 | 0.15 | 5.80 | 0.49 |
| Dense ombrophilous forest<br>(Floresta Ombrófila Densa) | — | 0.50 | <0.01 | 1.06 | <0.01 | — | 1.74 | 0.04 |
| Inland water body<br>(Corpo d'água continental) | 2.29 | 0.20 | 0.65 | 0.09 | 0.22 | 0.09 | 0.48 | 0.14 |
| Pioneer formation<br>(Formação Pioneira) | 0.72 | 0.10 | 1.53 | 0.03 | 0.18 | 0.03 | 0.27 | — |
| Unmapped area | 0.06 | — | 0.09 | — | — | — | — | — |

*Note.* Percentages are relative to the total area of each biogeographic unit. Original IBGE class names are given in parentheses. Dashes indicate no spatial overlap for vegetation classes. Unmapped area is the portion outside the vegetation layer. Values below 0.01% are shown as <0.01. Intersection areas and unit totals were measured in a Lambert azimuthal equal-area projection on GRS80 centred at 10° S and 40° W.

### Appendix S5 Subregionalisation and the final seven units

We evaluated $k = 1$–$6$ within each parent bioregion. The $k = 1$ solution represented an undivided bioregion. Cross-validation error was calculated from 50 folds. For each bioregion, we identified the smallest k whose error was within 3% and 5% of its minimum cross-validation error. Spatial discontinuity was assessed using the number of spatially connected components of the resulting units on the queen-contiguity graph. For contextual IndVal, only the focal bioregion was subdivided for each analysis, with the other two parent bioregions retained as separate groups.

#### Support for five subregions within B2

The $k = 5$ solution was the smallest within both cross-validation tolerances for B2. Increasing k from 5 to 6 reduced the error by 2.63%, and the minimum number of significant indicator taxa per subregion decreased from 22 to five. Moran’s I was higher at $k = 3$ and $k = 4$. The five-group partition retained significant indicators for every subregion while representing finer floristic variation than those coarser partitions (Table S5.1, Figure S5.1). The candidate subdivisions of B1 and B3 had far fewer significant indicator taxa per unit, and both parent bioregions were retained as single units.

**Table S5.1. Cross-validation, spatial configuration and contextual indicator diagnostics for all subregionalisation candidates.**

| Parent | k | CV error | Mean Moran’s I | Components | Units with indicators | Indicator taxa | Minimum per unit |
|---|---|---|---|---|---|---|---|
| B1 | 1 | 0.5918 | — | 22 | — | — | — |
| B1 | 2 | 0.5470 | 0.628 | 45 | 1 | 2 | 0 |
| B1 | 3 | 0.5121 | 0.597 | 60 | 1 | 1 | 0 |
| B1 | 4 | 0.4917 | 0.509 | 78 | 2 | 3 | 0 |
| B1 | 5 | 0.4713 | 0.555 | 78 | 3 | 4 | 0 |
| B1 | 6 | 0.4563 | 0.587 | 86 | 2 | 5 | 0 |
| B2 | 1 | 0.4945 | — | 19 | — | — | — |
| B2 | 2 | 0.4291 | 0.933 | 24 | 2 | 335 | 44 |
| B2 | 3 | 0.4077 | 0.935 | 27 | 3 | 335 | 40 |
| B2 | 4 | 0.3941 | 0.836 | 36 | 4 | 361 | 40 |
| B2 | 5 | 0.3822 | 0.767 | 49 | 5 | 359 | 22 |
| B2 | 6 | 0.3722 | 0.757 | 50 | 6 | 356 | 5 |
| B3 | 1 | 0.6213 | — | 25 | — | — | — |
| B3 | 2 | 0.5746 | 0.759 | 53 | 2 | 8 | 1 |
| B3 | 3 | 0.5513 | 0.765 | 60 | 3 | 9 | 2 |
| B3 | 4 | 0.5335 | 0.739 | 66 | 4 | 8 | 1 |
| B3 | 5 | 0.5165 | 0.743 | 71 | 5 | 13 | 1 |
| B3 | 6 | 0.5082 | 0.714 | 81 | 4 | 13 | 0 |

Indicator counts include significant associations with focal subregions only (999 permutations, Benjamini–Hochberg adjusted $p < 0.05$). At $k = 1$, the number of components refers to the parent bioregion.

#### Candidate subregions within B2

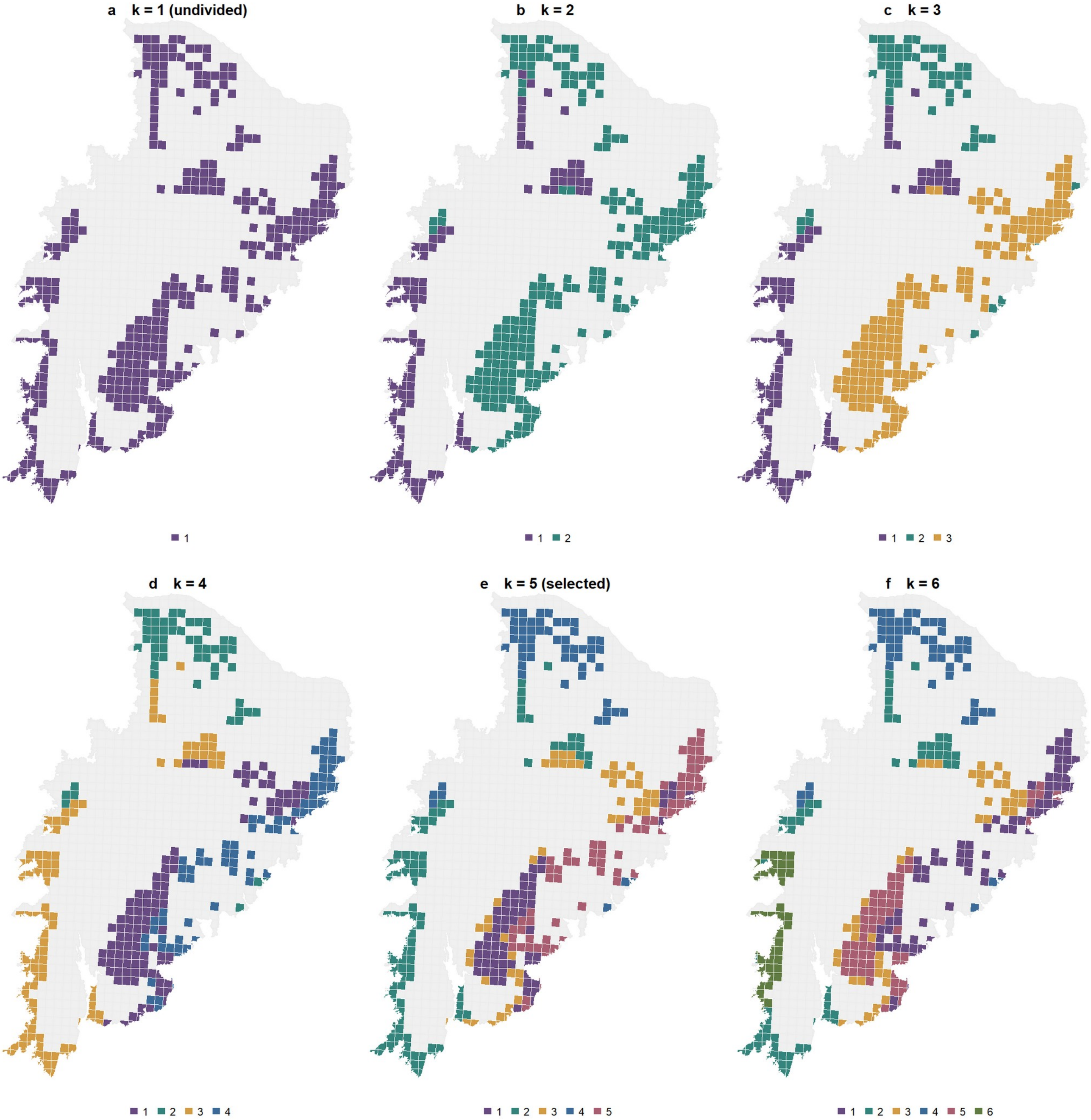


**Figure S5.1. Candidate partitions of the Mesic Caatinga Mosaics (B2) at k = 1–6, based on the floristic composition of 368 grid cells (0.25°). At k = 1, B2 is undivided. The selected partition has five subregions (k = 5). Grey cells provide geographic context. Subregion colours identify groups within each panel. The map uses SIRGAS 2000 / Brazil Polyconic (EPSG:5880).**

**Table S5.2. Taxa significantly associated with each of the five B2 subregions in the contextual IndVal analysis. See Supporting_Information_Tables.xlsx.**

#### Conditional spatial refinement of the B2 subregions

The subregional Random Forest was fitted to 367 B2 training cells using seven environmental predictors, 1,000 trees, three candidate predictors per split and a minimum node size of five. The finer-resolution prediction was restricted to pixels assigned to B2 by the parent Random Forest. Its out-of-bag accuracy was 85.3%. The median conditional classification support within B2 was 0.827 (Q25–Q75, 0.667–0.952) across 251,198 pixels. Conditional classification support is the maximum predicted class probability across the five B2 subregions.

**Table S5.3. Indicator taxa, training data and conditional classification probabilities for the five B2 subregions.**

| Subregion | Indicator taxa | Training cells | Pixels | Median probability | Q25–Q75 |
| --- | ---: | ---: | ---: | ---: | --- |
| B2.1 | 221 | 63 | 49,393 | 0.741 | 0.593–0.879 |
| B2.2 | 39 | 112 | 66,212 | 0.941 | 0.789–0.997 |
| B2.3 | 22 | 51 | 35,190 | 0.693 | 0.578–0.812 |
| B2.4 | 39 | 59 | 40,173 | 0.921 | 0.751–0.984 |
| B2.5 | 38 | 82 | 60,230 | 0.812 | 0.671–0.913 |

#### Aridity across the seven floristic units

**Table S5.4. Aridity summaries for the 0.25° floristic grid and mapped areas of the final continuous units, ordered from lowest to highest median aridity index. ARI values are on the source raster scale. Mapped areas agree at the precision shown with the unit-area denominators used in Table S4.3.**

| Unit | Grid cells | Median ARI | Q25 | Q75 | Mapped area ($km^2$) |
| --- | ---: | ---: | ---: | ---: | ---: |
| B1 | 412 | 4,230 | 3,542 | 4,940 | 321,123 |
| B2.5 | 82 | 5,303 | 4,597 | 6,061 | 50,679 |
| B3 | 477 | 5,360 | 4,621 | 6,181 | 337,920 |
| B2.3 | 51 | 5,379 | 4,598 | 5,757 | 29,585 |
| B2.1 | 63 | 5,863 | 5,290 | 6,453 | 41,279 |
| B2.4 | 59 | 6,168 | 5,493 | 7,562 | 34,206 |
| B2.2 | 113 | 6,452 | 6,057 | 6,944 | 55,335 |

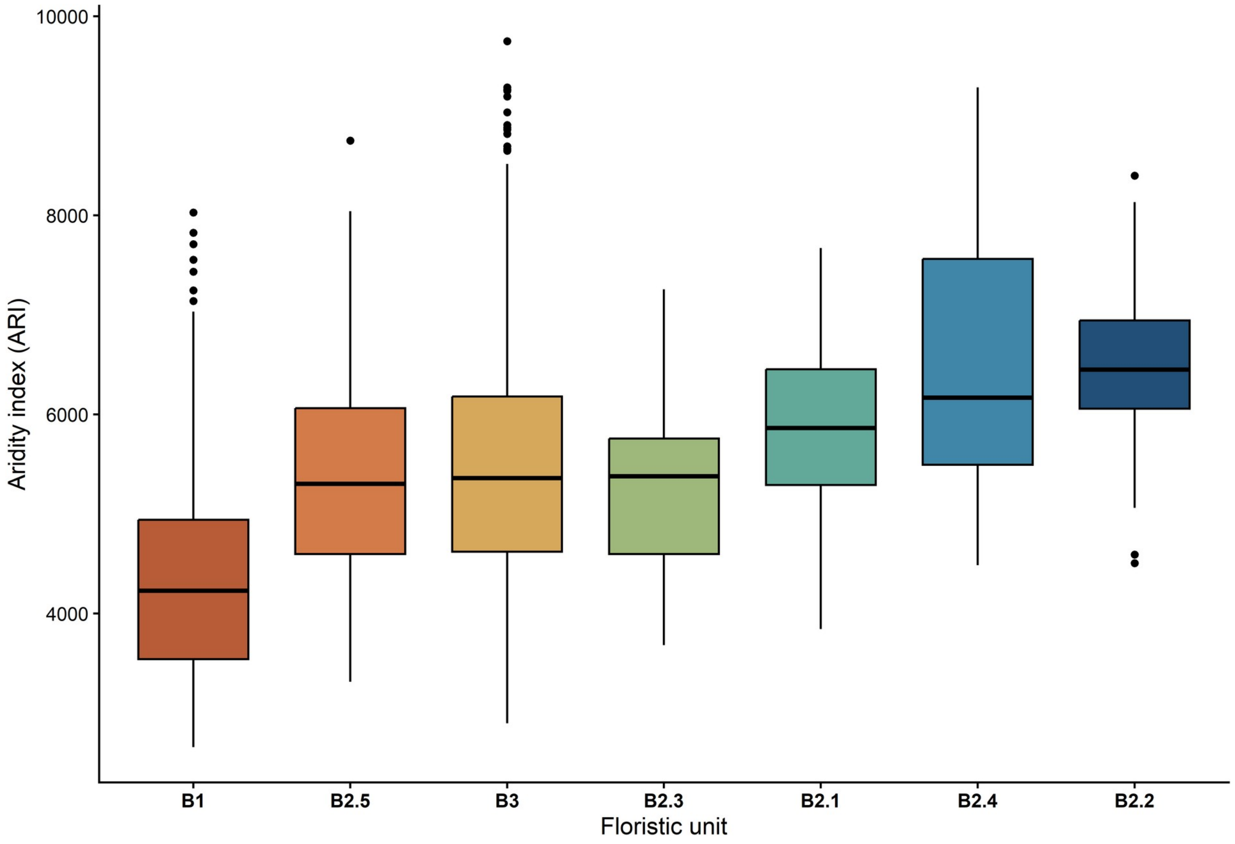


**Figure S5.2. Aridity index distributions for the seven floristic units, ordered by median ARI. Boxes span the 25th to 75th percentiles, the horizontal line marks the median, and whiskers extend to the most extreme observations within 1.5 interquartile ranges of the boxes. Points beyond the whiskers are shown individually. Higher ARI indicates wetter conditions. ARI is shown on the source raster scale (dimensionless ratio × 10,000).**

**Table S5.5. Out-of-bag confusion matrix and permutation importance of the environmental predictors for B2 subregions. See Supporting_Information_Tables.xlsx.**
